# MiniBiosphere: Design and Validation of Laboratory Scale Platform for Controlled Environment Plant Research

**DOI:** 10.64898/2026.12.09.772504

**Authors:** Konert Grzegorz, Nabuti Joshua, Pyytövaara Samuli, Zelioli Luca, Nevalainen Paavo, Yli-Alho Jani, Chen Kuan-Hsun, Heikkonen Jukka, Tikkanen Mikko

**Author notes:** Corresponding authors: Konert Grzegorz –, Mikko Tikkanen.

## Abstract

Controlled environment agriculture (CEA) requires experimental approaches that connect plant physiological responses with environmental treatments and the technical resources required to generate them. Such integration is important for translating fundamental plant research into the development of more efficient cultivation technologies. Here, we present MiniBiosphere, a modular laboratory scale research platform designed to investigate interactions between equipment operation, environmental conditions, and plant responses. The system combines eight independently programmable illumination spectral types ranging from UV-B to far-red, individual pot irrigation, alternative automated imaging configurations, chamber level CO₂ exchange measurements, and centralized experimental control and data acquisition.

The platform was evaluated with a lettuce (*Lactuca sativa* L.) experiment using sequential lamp duties of 30%, 40%, 60%, 80%, and 40%. Automated plant imaging enabled non-destructive monitoring of projected leaf area, while environmental measurements documented actual cultivation conditions relative to programmed setpoints. Sealed-chamber CO₂ measurements demonstrated the ability to detect changes in net chamber CO₂ exchange, with uptake increasing across the increasing illumination settings and decreasing following the return to 40% lamp duty. Additional measurements characterized substrate-containing background CO₂ exchange and physical chamber leakage, supporting the interpretation of the physiological measurements.

The illumination system was independently characterized through direct electrical power and photon flux density measurements, complemented by an empirical model for estimating power consumption under different spectral channel combinations. Together, these results demonstrate the coordinated operation of MiniBiosphere’s principal experimental functions and provide a basis for investigating plant responses alongside the actual environmental conditions and technical requirements of their treatments. The modular architecture supports laboratory research connecting fundamental plant physiology with the development and evaluation of more resource efficient CEA strategies.

## 1. Introduction

Controlled-environment agriculture (CEA) allows plants to be grown in specified environmental conditions and opens up a range of opportunities to study the response of plant physiology to light levels, temperature, humidity, CO₂ concentration and water availability (Shamshiri et al., 2018; Hemming et al., 2020). This knowledge can enhance future methods of cultivation, especially in areas that need artificial illumination and environmental control for prolonged periods of the year (Benke and Tomkins, 2017; Graamans et al., 2018). However, artificial illumination and environmental conditioning contribute substantially to the energy demand of CEA facilities, making the relationship between plant productivity and technical resource requirements particularly important (Engler and Krarti, 2021; Graamans et al., 2018). The importance of these relationships also depends on the cultivation context, as the sustainability and resource efficiency of different CEA approaches are influenced by local climate, energy availability, production requirements, and opportunities for resource integration (Orsini, 2026). To optimize cultivation technologies, however, it is necessary to go beyond simply assessing crop yields based on established cultivation environments. We also need experimental methods that link plant biology directly to how the equipment operates and performs (Hemming et al., 2020; Kaiser et al., 2024).

Research on plant–environment interactions typically uses a combination of complementary, established types of instruments. Controlled environment chambers offer the facilities to grow plants under specific conditions (Granier et al., 2006). Dedicated gas exchange systems, imaging equipment, and optical sensors reveal physiological activity, plant growth rates, and light properties (Kölling et al., 2015; Tisné et al., 2013). These techniques provide impressive levels of analysis, but performing environmental manipulations, plant observation, and equipment related measurements within a single experimental protocol remains an important experimental design problem. Existing research platforms have addressed different aspects of this challenge through automated phenotyping, programmable growth environments, and real-time canopy gas exchange measurements (Castelló Ferrer et al., 2019; Salvatori et al., 2021; Cafuta et al., 2021). Integrated sensor networks have also demonstrated the value of combining environmental monitoring and data acquisition within plant factory research facilities (Montoya et al., 2020). Although existing research platforms demonstrate many of these individual capabilities, their reported configurations do not combine the same range of functions often requested in plant research facilities. MiniBiosphere brings together independently programmable UV up to far-red illumination spectrum, individual pot irrigation, alternative automated imaging arrangements, and chamber level CO₂ exchange measurements without transferring plants from their cultivation positions, thus allowing highly non-invasive observations. Importantly, the platform also incorporates characterization of the illumination system actual photon output and electrical requirements, allowing researchers to investigate plant responses not only in relation to prescribed environmental settings, but also to the physical treatments delivered and the resources, and their cost, required to generate them. This integration provides a distinct experimental approach for studying “equipment to environment to plant” interactions within a single configurable laboratory platform.

MiniBiosphere is designed as a modular laboratory scale research platform rather than as a scaled down production greenhouse. Its configurable architecture allows researchers to adapt experimental treatments and the associated measurement instrumentation according to different scientific requirements. One important aspect of MiniBiosphere as a research platform is its programmable lighting system, consisting of eight independently controllable spectral types ranging from UV through visible to far-red wavelengths. Previous experimental studies have demonstrated the physiological importance of these spectral regions, including UV-B-mediated photomorphogenic regulation, the contribution of far-red photons to canopy photosynthesis in combination with shorter wavelengths, and the effects of supplementary UV-A and far-red illumination on lettuce growth and nutritional characteristics (Rizzini et al., 2011; Zhen and Bugbee, 2020; Yan et al., 2023). This system offers possibilities for studying how plant growth and physiology are affected by different lighting intensities, spectra, and photoperiods. Along with environmental control and imaging systems, this platform should enable studies of interactions between light quality, quantity, fluctuations, carbon dioxide levels, and air humidity. The availability of alternative imaging configurations further allows experiments to prioritize fixed or adjustable camera positioning according to their scientific requirements.

By combining plant measurements with the characterization of equipment, MiniBiosphere provides an experimental approach for investigating the connection between biological responses and technical requirements of controlled environment treatments. For example, chamber CO₂ uptake measurements under different lamp duties can be compared with measured photon flux density and electrical power consumption to investigate the relationship between illumination requirements and photosynthetic performance. Such comparisons may also provide a basis for evaluating the electricity costs of different illumination strategies, once the corresponding operating conditions and energy prices are considered. The electrical characterization of the illumination system can also be used to develop prediction models for estimating the electricity requirements of different spectral treatments, providing a basis for experimental planning and future comparisons of illumination costs once operating schedules and energy prices are considered. This connection between the technical and biological aspects of a controlled environment is important for designing and assessing subsequent CEA approaches (Graamans et al., 2018; Kaiser et al., 2024). Importantly, because this is a research grade system, short-term chamber measurements cannot be used as direct estimates of commercial production efficiency.

In this work, we present the design and implementation of the MiniBiosphere, along with a first operational test of the device with lettuce (*Lactuca sativa* L.). This experiment investigates the response of chamber CO₂ uptake to a series of illumination steps, while plant images and environmental measurements provide complementary information about the cultivation conditions. Initial testing showed that CO₂ uptake changed with light intensity in the direction expected from photosynthetic activity, providing an initial operational demonstration of the system’s response monitoring capabilities.

Accordingly, the present study focuses on the MiniBiosphere architecture and its initial operational evaluation, using a lettuce cultivation experiment and supporting technical measurements to demonstrate the integration of its principal experimental functions.

## 2. Related work

Research platforms for controlled environment plant studies have been developed to address several complementary experimental requirements, including environmental regulation, automated plant phenotyping, and physiological gas exchange measurements. Although these functions frequently overlap, existing systems differ considerably in their experimental or growth objectives, measurement capabilities, and levels of specialization.

One group comprises programmable cultivation facilities and integrated environmental monitoring systems. Castelló Ferrer et al. (2019) developed the OpenAg Personal Food Computer, a compact, modular platform designed for programmable plant cultivation and the sharing of experimental growth conditions. In this work, sensor and actuation, lighting, imaging, and software-based computer control are integrated in a research platform-based architecture. Cafuta et al. (2021) proposed a scientific greenhouse research architecture integrating distributed environmental and nutrient monitoring, data management, and a movable sensing and imaging platform, with experimental testing of a model of the proposed positioning system. Montoya et al. (2020) developed and tested a low cost sensor network in a lettuce plant factory, comparing air temperature, relative humidity, and canopy temperature measurements with research-grade reference instrumentation. These studies demonstrate the emerging need for integrated sensing and automation systems, and the diverse approaches available to provide experimental information for controlled culture systems.

A second group focuses on automated plant phenotyping and reproducible treatment application. The PHENOPSIS platform developed by Granier et al. (2006) enabled controlled in soil water deficit experiments through automated individual plant weighing, irrigation, and imaging under monitored growth conditions. Tisné et al. (2013) subsequently demonstrated the Phenoscope platform, which combines automated watering and imaging with systematic plant repositioning to reduce spatial environmental variability and support high-throughput phenotypic analysis. These platforms show that automated imaging, individual plant treatment, and environmental control can be integrated effectively for quantitative plant research. Their principal emphasis, however, is on phenotypic characterization and the reproducibility of individual plant treatments rather than the combined investigation of carbon exchange and equipment operating characteristics.

Kölling et al. (2015) developed EGES-1, an eight-chamber system for repeated measurements of whole-shoot CO₂ and water vapor exchange, using daily plant images to normalize measurements by projected leaf area. More recently, Salvatori et al. (2021) introduced DYNAMISM, a twelve-chamber open flow system capable of measuring canopy CO₂ and water vapor exchange under programmable, dynamically varying white LED illumination. Its measurement architecture and experimental validation allow repeated evaluation of canopy gas exchange, including responses to fluctuating light conditions. These systems demonstrate that integrated plant scale gas exchange measurements and light studies are established research approaches. Their principal strengths is in physiological measurement performance and experimental replication, while their reported instrumentation configurations differ from systems prioritizing broader spectral programmability and alternative plant imaging arrangements.

The MiniBiosphere platform was developed to address a different combination of research requirements. Rather than aiming to replace specialized high throughput phenotyping systems or reference grade gas exchange instruments, MiniBiosphere integrates controlled cultivation, programmable illumination spanning UV, visible, and far-red wavelengths, individually addressable irrigation, automated imaging, chamber level CO₂ measurements, and centralized experimental data acquisition within a laboratory scale research platform. Its two imaging configurations further support different research workflows, using either fixed camera viewpoints or automated camera repositioning that can be further expanded with data processing pipelines for more precise leaf area calulations.

The principal research value of our architecture lies in the possibility of examining plant responses and technical operating conditions within the same experimental framework (Table 1). For example, illumination treatments can be investigated in relation to chamber level CO₂ uptake and projected plant growth, while the optical and electrical characteristics of the lighting equipment provide complementary information about treatment requirements and costs. This integration is intended to support research into plant–environment–equipment interactions rather than maximize production efficiency within the experimental chamber itself. The present study introduces this architecture and provides an initial operational demonstration, while more extensive characterization of individual subsystems and advanced control applications remain subjects for subsequent research.

**Table 1.** Comparison of selected controlled environment research platforms based on their principal experimental objectives, illumination capabilities, imaging and irrigation arrangements, and gas exchange measurement methods.

| **Platform** | **Main strength** | **Lighting** | **Imaging / irrigation** | **Gas exchange** |
|---|---|---|---|---|
| DYNAMISM<br>Salvatori et al., 2021 | Dynamic canopy physiology, 12 chambers. | Independently dimmable white LEDs; programmed fluctuations. | No integrated phenotyping arrangement reported. Regular watering. | Open-flow CO<sub>2</sub> and H2O analysis using IRGA. |
| EGES-1<br>Kölling et al., 2015 | Parallel, long-term whole-shoot gas exchange; 8 chambers. | Experimental changes in external growth environment illumination. | Daily photographs for projected leaf area; integrated irrigation not reported. | Flow-controlled CO<sub>2</sub> and H<sub>2</sub>O measurements using IRGA. |
| OpenAg PFC<br>Ferrer et al., 2019 | Modular cultivation with programmable climate. | Independently controllable red, blue and white LEDs. | Two fixed cameras; hydroponic water and nutrient dosing. | CO<sub>2</sub> concentration sensing; quantitative plant CO<sub>2</sub> exchange not reported. |
| PHENOPSIS<br>Granier et al., 2006 | Reproducible water deficit phenotyping. | Controlled photoperiod with fluorescent and sodium lighting. | Automated individual watering, weighing and imaging. | Integrated CO<sub>2</sub> flux measurement not reported. |
| Phenoscope<br>Tisné et al., 2013 | High throughput plant phenotyping. | Controlled growth environment; no dedicated spectral lighting reported. | 735 individually handled pots, watering and zenithal imaging. | Integrated CO<sub>2</sub> flux measurement not reported. |
| Cafuta et al. 2021 | Greenhouse research facility architecture; movable sensor platform prototype. | Environmental and spectral light sensing; light regulation proposed. | Movable sensing concept and additional research instrumentation. | CO<sub>2</sub> concentration sensing proposed; plant CO<sub>2</sub> flux not demonstrated. |
| Montoya et al. 2020 | Research plant factory sensor network. | Monitoring focused. External facility provides illumination. | Environmental, canopy-temperature and nutrient-solution sensing. | No chamber level carbon exchange measurement described. |
| MiniBiosphere | Configurable multiparameter experimental platform. | Eight independently controlled spectral types, including UV and far-red. | Alpha/Beta automated imaging; independently addressable pot irrigation. | Sealed chamber CO<sub>2</sub> measurements. |

## 3. MiniBiosphere description

This section presents the physical design and structure of MiniBiosphere subsystems. The growth chamber, environmental regulation, programmable illumination, and automated imaging arrangements are described to illustrate how the platform provides controlled cultivation conditions and integrated plant monitoring capabilities. Particular attention is given to the modular design, which allows experimental components to be adapted according to different research requirements.

### 3.1. System Overview

MiniBiosphere is a modular, laboratory-scale controlled environment research platform created to examine the relationships between plant physiological processes, experimentally prescribed environmental conditions, and the technology systems used to create those settings. The platform is intended to offer customizable experimental treatments and integrated monitoring capabilities inside a shared growth environment, as opposed to operating as a scaled-down commercial greenhouse. Plant culture, programmable lighting, irrigation, environmental management, imaging, gas exchange measurements at the chamber level, computerized control, and data collection are all integrated into its architecture.

Within a single structural frame, the system is divided into distinct functional compartments. The main area for biological research is the growth chamber, which has a freely removable growth platform that can hold up to nine plants. Programmable spectral treatments are provided by an illumination unit above the growth chamber. The imaging infrastructure is housed in a separate upper compartment, and other compartments hold electronics, embedded control hardware, fluid handling interfaces, and environmental control equipment. The overall external dimensions of the mechanical structure, which is made up of 30 × 30 mm aluminum profiles, are roughly 600 × 600 × 1900 mm (Figs. 1 and 2A).

**Figure 1.**
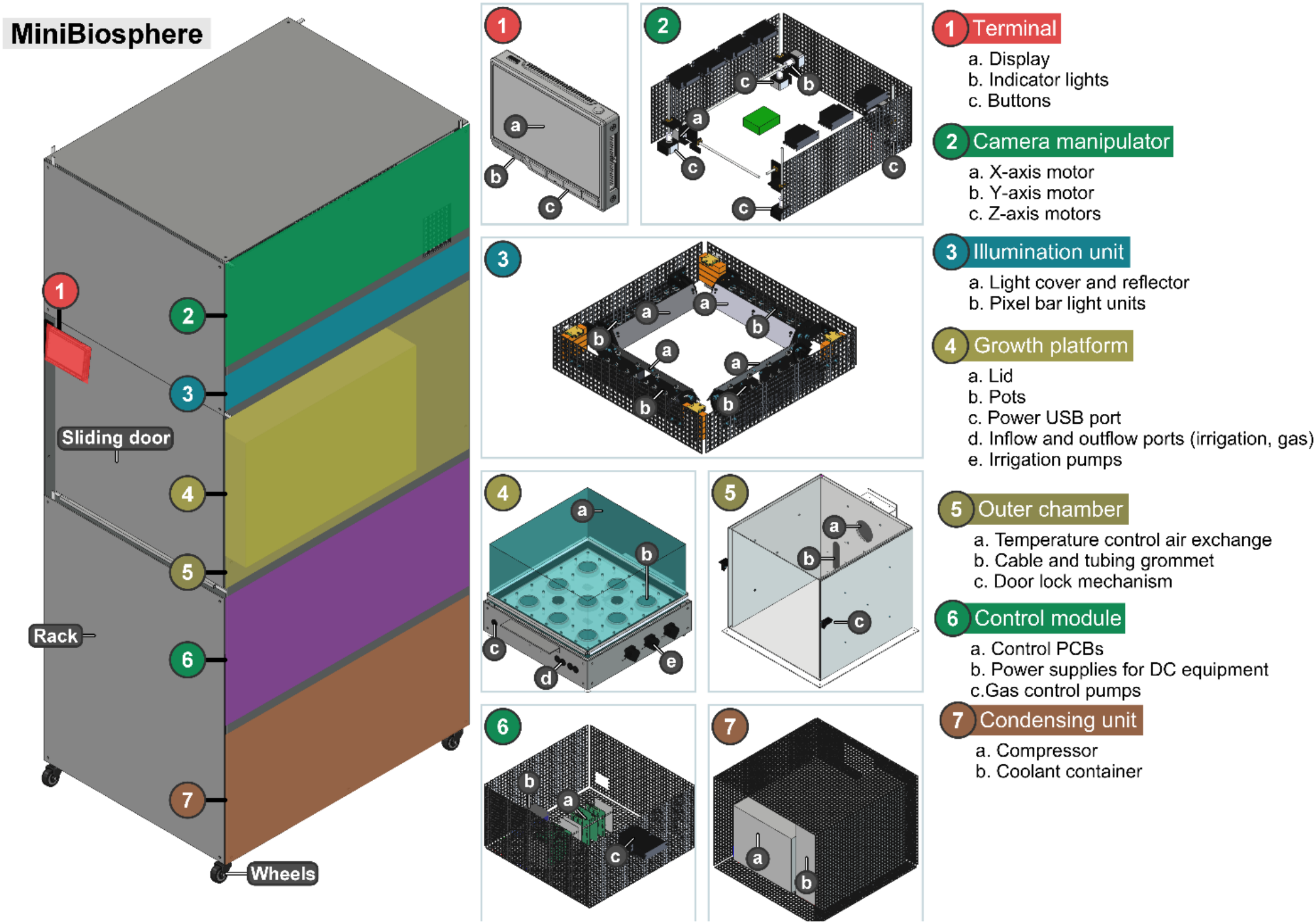
The MiniBiosphere automated plant growth system. Device features a central cultivation chamber equipped with comprehensive environmental controls, including attached illumination, thermal management, and irrigation modules. External components include paired reservoirs for water supply and drainage, as well as an external gas mixing unit designed to facilitate precise, volumetric injections of concentrated carbon dioxide.

**Figure 2.**
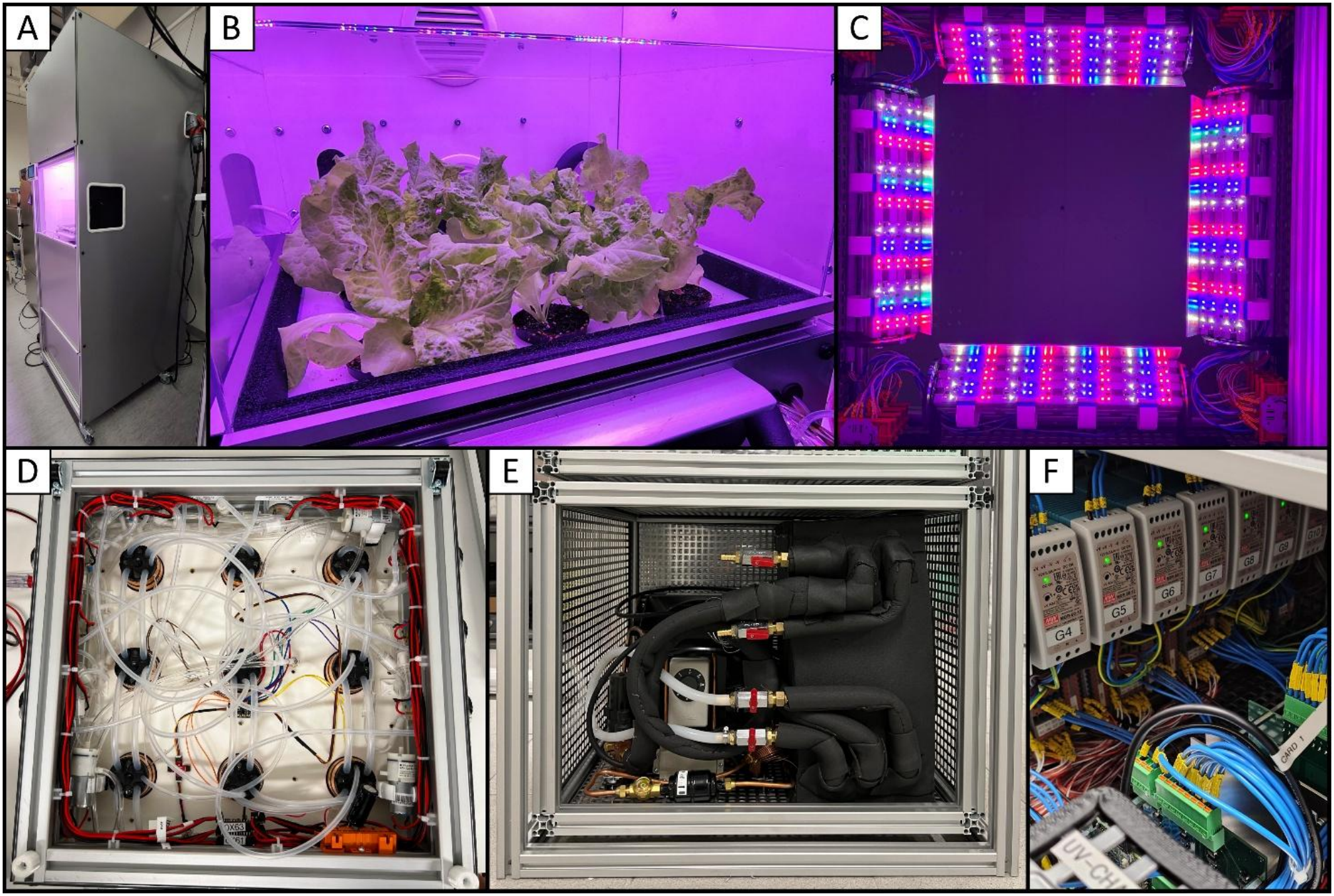
Photographic overview of the MiniBiosphere platform and its principal subsystems. A) Exterior view of the assembled MiniBiosphere unit. B) Lettuce plants cultivated inside the growth chamber. C) View of the illumination module from the plant perspective. D) Underside of the growth platform showing irrigation tubing and electrical connections. E) Cooling system compartment showing insulated coolant circulation lines and associated components. F) Electrical power supply and control electronics in the control unit.

**Figure 3.**
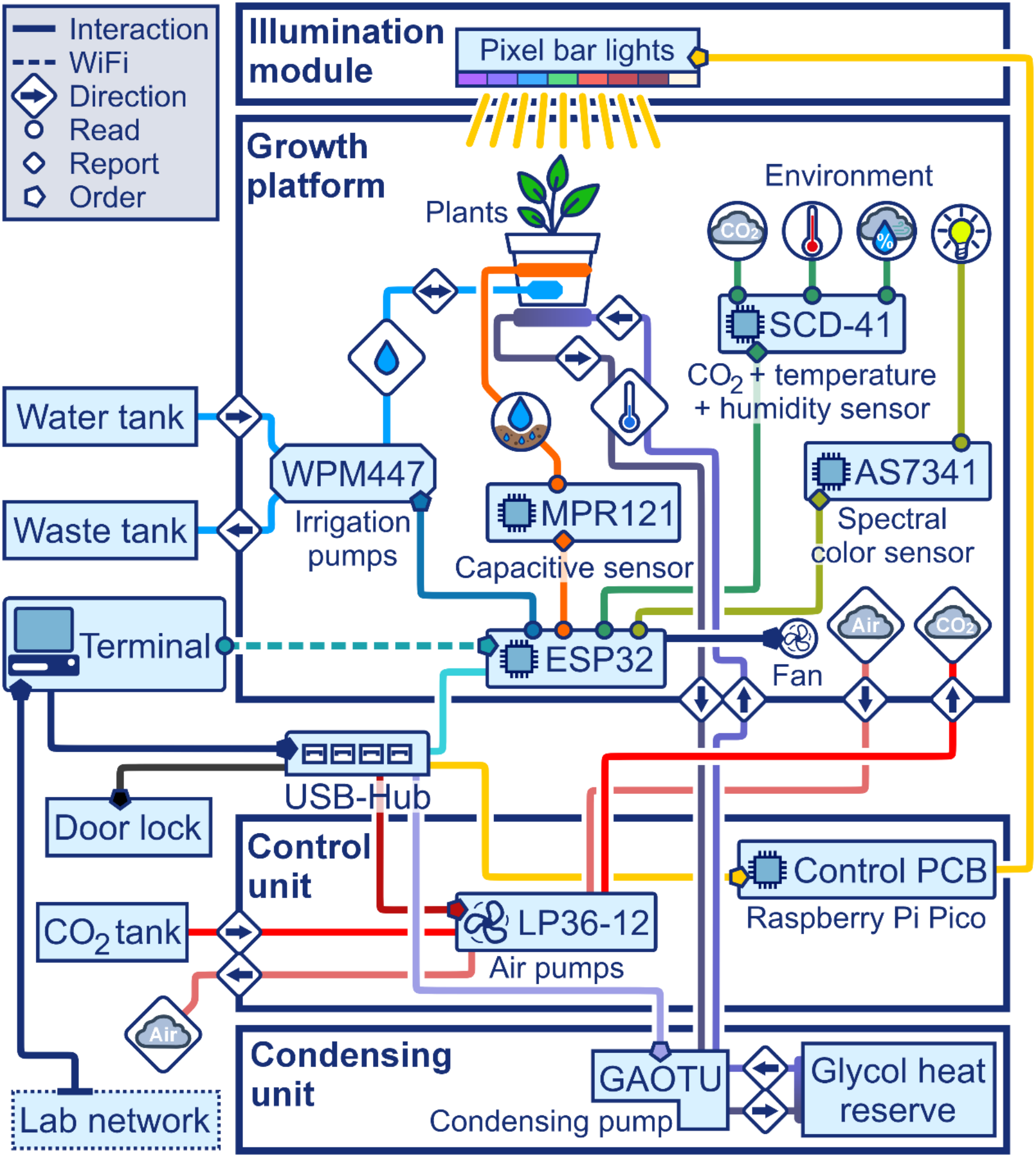
Schematic overview of the MiniBiosphere architecture, including its sensing, control, and communication pathways. Here interactions are presented into four sections: the illumination module, growth platform, control unit, and condensing unit. Environmental conditions are monitored using sensors for CO₂ concentration, temperature, relative humidity, and light, while additional capacitive sensing supports soil moisture monitoring. An ESP32 microcontroller and a Raspberry Pi Pico based control PCB coordinate sensor readings, actuator commands, and communication with the central terminal (Raspberry Pi compute unit). The system integrates programmable illumination, irrigation and CO₂ delivery, and liquid-based thermal management.

**Figure 4.**
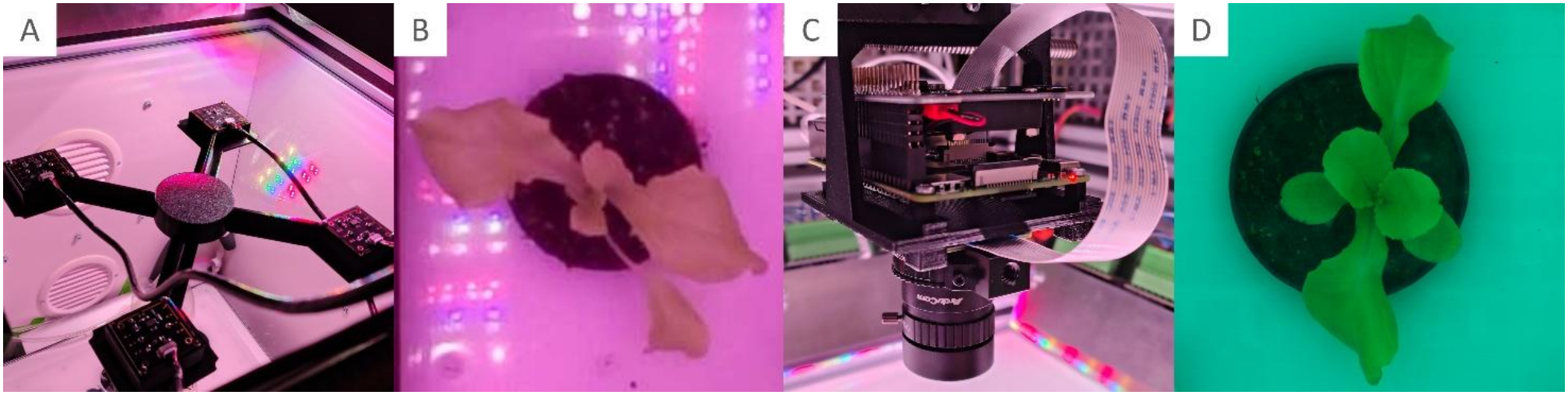
**Imaging systems and representative plant images obtained using the MiniBiosphere Alpha and Beta units**. (A) Fixed multi-camera imaging system installed above the growth platform in the MiniBiosphere Alpha unit, enabling static, continuous monitoring. (B) Representative image of a plant acquired using the Alpha imaging system. (C) Camera assembly mounted on a 3 axis (XYZ) positioning system in the MiniBiosphere Beta unit, allowing a single camera to be moved above individual plants for image acquisition. (D) Representative image of a plant captured using the Beta imaging system. The two configurations illustrate alternative approaches to automated plant imaging: simultaneous monitoring using stationary cameras in the Alpha unit and sequential image acquisition using a movable camera in the Beta unit.

A modular design was chosen to isolate the biological environment from supporting technical equipment, while still allowing accessible interfaces between subsystems. Gas delivery lines, irrigation and drainage tubing, electrical wiring and control interfaces are routed through designated passages that allow access to individual components for maintenance or experimental preparation. External gas and liquid connections enable the CO₂ supply, irrigation and air exchange operation to be changed without the need for routine opening of the plant growth compartment.

A key design issue is the ability to retain the same general cultivation infrastructure and to adapt selected experimental components. The plant platform is removable to access the cultivation positions with their respective irrigation and sensing interfaces. The illumination system is capable of modifications to the programed spectral composition and intensity, and alternative imaging arrangements can be chosen according to the needs of a particular study.

The platform has been developed in two build configurations (Alpha & Beta). MiniBiosphere Alpha uses four stationary cameras for repeated observations from fixed viewpoints, MiniBiosphere Beta uses an automated XYZ manipulator with a single movable camera. The configurations are based on the same general research platform concept but with alternative approaches for plant imaging.

The environmental monitoring and equipment operation is coordinated by embedded controllers and a terminal unit structured on the Raspberry Pi (Raspberry Compute module 4 with a display; reTerminal). The terminal allows the user to visualize status and control the local equipment, monitor experiments and communicate with other data-management services (Fig. 2F). In the current architecture, a terminal experimental measurement can be received by a separate server through a network based communication interface and archived by S3 compatible object storage: RustFS. This split allows the local operation of the instrument to be managed independently of the longer-term research data infrastructure.

The resulting architecture is designed to support experiments where illumination, temperature, humidity, CO₂ levels, and irrigation schedules can be set while plant observations and environmental measurements are collected in the same database. The goal is to enable systematic investigations of plant-environment-equipment interactions, not just to optimize crop yield inside the instrument.

### 3.2. Plant Growth Chamber

The plant growth chamber is the core experimental module of MiniBiosphere. This chamber was designed to allow an enclosed growing environment with individual plant positions, irrigation points, and environmental sensors, and enable chamber-level gas measurements of plants without the need to transfer them to another instrument (Fig. 2B).

The chamber walls, roof and floor are constructed using acrylic, walls have additional foam-PVC panels mounted within aluminum profiles. The roof consists of a 4 mm acrylic sheet, while the floor incorporates an additional insulating layer and approximately 10 mm of foam separation to reduce conductive heat transfer. The rear wall contains inner and outer foam-PVC elements with space for thermal insulation and environmental control connections. Two openings accommodate electrical cables, gas exchange tubing, irrigation lines, and thermal management interfaces. These passages incorporate gaskets and insulated inserts to reduce unintended exchange between the chamber and its surroundings.

A removable growth platform is positioned within center of the chamber. Its principal cultivation area measures 360 × 360 mm and contains nine defined plant positions arranged in a 3 × 3 grid with a distance from centers of 120 mm. The platform is an individual module that can be easily removed while being still functional. his allows ease of experimental preparation, access to the plant containers, and maintenance of the underlying instrumentation. Such arrangement allows transferring plants inside growth platforms to short treatment facilities, if needed, while not removing plants from their positions.

The growth platform consists of a multilayer assembly constructed from acrylic and foam-PVC elements. The upper layer supports the plant pot-spots, while the underlying layers accommodate irrigation tubing, sensor connections, and associated electronic and mechanical components. The protected lower compartment also provides space for motor control hardware and the interfaces required to operate the irrigation.

Each plant position is connected to an individually addressable irrigation line, allowing watering schedules to be assigned independently rather than requiring simultaneous watering of all containers (Fig. 2D). Water is supplied through the corresponding pumps, while excess liquid can be collected through the drainage arrangement operated by the same pumps. This configuration allows researchers to apply different watering programs to individual plants during experiments. The platform also incorporates per each pot capacitive sensor. These provide a means of monitoring changes in electrical properties and thus can be mapped to the level of soil moisture in pots.

For gas exchange measurements, a transparent acrylic lid measuring approximately 400 × 400 × 200 mm, with a wall thickness of 2 mm, is positioned over the cultivation area. This enclosure establishes a nominal gas measurement volume of approximately 31.36 L, with the effective volume determined by the internal geometry and displaced components. The separate lid arrangement was also chosen to allow the gas measurement volume to be adapted to plants of different sizes by using enclosures of alternative dimensions, while retaining the same general cultivation platform. Such changes would require corresponding determination of the effective gas volume and characterization of the chamber background loss. During measurement periods, the enclosed atmosphere can be temporarily isolated from external gas exchange while the plants remain in their cultivation positions. This arrangement allows changes in the chamber CO₂ concentration to be monitored during a temporarily isolated measurement period, while internal air circulation reduces local concentration gradients around the sensor. The measurement approach nevertheless requires consideration of chamber leakage, and sensor response delays. These factors are addressed in the experimental methodology.

The chamber therefore supports two complementary functions: cultivation under prescribed environmental conditions and gas exchange measurements within the same conditions. This integration reduces the need for routine plant transfer between growth and measurement environments.

### 3.3. Climate control and gas regulation

Environmental regulation in MiniBiosphere is implemented through separate heating, cooling, air circulation, humidity management, and gas delivery subsystems. These components allow environmental conditions to be set during cultivation and provide the means to monitor changes resulting from treatments.

Temperature regulation is provided by a combined heating and cooling assembly positioned at the rear of the growth chamber (Fig. 2E). Heating is supplied by a 400 W electrical heater coupled to a air circulation system. Cooling is achieved using a radiator supplied with a glycol-water mixture from a cooled reservoir located in the lower technical compartment. Circulation pumps transport the coolant through silicone tubing to the cooling elements, while the rear ventilation assembly distributes conditioned air within the growth chamber.

The thermal management circuit incorporates a reservoir containing approximately 23 kg of a 50% propylene glycol mixture. This reservoir provides thermal buffering between the refrigeration equipment and the growth chamber cooling interface. The arrangement was designed to accommodate heat exchange between the chamber and its surroundings, including thermal loads arising from illumination and other equipment.

Humidity management is coupled to the cooling system. As air passes over sufficiently cold surfaces, water vapor may condense and be removed from the circulating air. The system therefore provides a means of reducing excess humidity, while temperature and relative humidity measurements allow the resulting chamber conditions to be monitored. Because relative humidity depends on air temperature, changes in illumination or thermal management activity may influence measured relative humidity even when the absolute amount of water vapor changes only slightly. During the present validation experiment, relative humidity was regulated primarily through air replacement using the chamber pumps, whereas a separate internal air recirculation system for humidity removal remains under development.

The interaction between environmental variables is an important consideration in the experimental design of MiniBiosphere. For example, increasing LED output may increase the thermal load on the cultivation chamber, which can affect temperature, relative humidity, and cooling system operation. Monitoring these variables alongside illumination treatments allows researchers to characterize the actual conditions associated with a set experiment rather than relying exclusively on the commanded settings.

Gas supply is provided through external equipment connected to the MiniBiosphere by dedicated delivery tubing. During the present experiment, an external gas mixing unit was used to supply CO₂-enriched air to the growth chamber, with the gas handling subsystem providing the means to adjust the chamber CO₂ concentration during cultivation and establish elevated initial CO₂ conditions for gas exchange measurements. As the gas supply is separated from the main MiniBiosphere structure, the arrangement also allows alternative gas sources and mixtures to be introduced according to the requirements of different experiments, provided that the appropriate gas handling and monitoring equipment is used.

The gas handling architecture also provides possibilities for further development of internal air treatment systems without exchanging chamber air with the external environment. One proposed arrangement uses the existing pump interfaces to circulate air from the growth platform through a soda lime cartridge, where CO₂ is absorbed before the air is returned to the chamber allowing experiments with below ambient CO₂ values. Preliminary tests of this approach have already been performed, although further adjustments and validation are required. A second arrangement is being considered for humidity regulation, where air would be circulated through tubing in contact with a cooled surface, allowing water vapor to condense and be collected before the air is returned to the chamber. The returning air will be warmed to minimize changes in chamber temperature. These systems could provide additional ways to regulate CO₂ concentration and relative humidity without replacing the chamber atmosphere, allowing experiments where external air exchange is undesirable. Neither arrangement was used as an active control function during the present lettuce validation experiment.

Two operating modes are distinguished. During normal cultivation, the gas delivery and air exchange interfaces can be operated to regulate the chamber atmosphere. During a sealed gas exchange measurement, the chamber is temporarily isolated from external gas exchange, while internal circulation is maintained and the resulting CO₂ concentration trajectory is recorded.

The thermal and gas regulation components are interfaced with the central control system, which provides environmental setpoints, scheduled operation, and sensor-based monitoring. The present work describes the implemented environmental control architecture and its operation during the baseline cultivation experiment.

### 3.4. Illumination system

The MiniBiosphere illumination system was developed to provide researchers with independently programmable spectral treatments within the cultivation environment. Unlike an illumination arrangement designed solely to deliver a fixed horticultural spectrum, the system permits adjustment of intensity settings and treatment timing, thereby supporting experimental investigations of plant responses to different light conditions. The illumination compartment measures approximately 535 × 540 × 100 mm and contains an LED assembly (Pixel lights; Versa Elements) arranged in a 4 × 4 spatial matrices (Fig. 2C). The electrical design uses current limited LED circuits and pulse width modulation (PWM) to control the respective lamp outputs.

The assembly provides eight nominal spectral types: UV-B, UV-A, blue, green, red, deep-red, far-red, and white. Independent output control enables the programmed combination of different spectral components and the adjustment of their relative contributions during an experiment. The inclusion of UV and far-red illumination extends the range of potential experimental treatments beyond conventional visible light cultivation. UV-B and UV-A exposures can be used in appropriately designed investigations of light associated signaling, developmental regulation, or stress responses. Far-red illumination enables experiments concerning spectral interactions, shading, photomorphogenic responses, and plant performance under extended photosynthetic photon conditions.

The measured narrowband emission peaks are approximately 448 nm for blue, 525 nm for green, 632 nm for red, 656 nm for deep-red, and 727 nm for far-red. The white channel exhibits a broader emission profile, including a peak blue component near 441 nm and a longer-wavelength component with a local maximum near 603 nm. The reported emission ranges for UV-B (280–315 nm) and UV-A (370–380 nm) are derived from manufacturer specifications rather than direct spectral measurements in the present configuration (Table 2).

**Table 2.** FWHM – full width at half maximum. *as reported by manufacturer.

| **LED channel** | **Measured peak wavelength [nm]** | **FWHM range [nm]** | **Broad 10%-of-peak range [nm]** |
|---|---|---|---|
| UV-B | - | 280-315* | - |
| UV-A | - | 370-380* | - |
| Blue | 448 | 440–457 | 430–473 |
| Green | 525 | 510–544 | 496–570 |
| Red | 632 | 623–640 | 608–649 |
| Deep-red | 656 | 645–663 | 629–671 |
| Far-red | 727 | 704–737 | 683–747 |
| White | - | 514–657 | 419–710 |

PWM control allows each available spectral output to be operated according to a defined experimental intensities needs. Researchers can therefore construct treatments involving individual channels, mixtures of visible wavelengths, the addition of far-red radiation, controlled UV exposure, or changes in illumination settings over time. Such treatments may be applied alongside prescribed temperature, CO₂, humidity, and irrigation conditions, enabling investigations of interactions between illumination and other environmental variables.

The electrical power consumption of the illumination system was characterized at different lamp duties, both with the six non-UV spectral channels operating together and with the individual spectral channels operating separately. These measurements were complemented by measurements of photon flux density at the plant cultivation level, allowing the relationship between illumination output and electrical requirements to be evaluated under the tested lamp settings.

During the lettuce validation experiment, the six non-UV illumination types were operated at matching commanded duty percentages, and the overall illumination setting was varied between experimental days. Thus, the biological experiment demonstrates the response of the integrated measurement system to changes in the intensity setting of one fixed spectral mixture. The principal research value of the illumination subsystem is its ability to provide configurable experimental light programmes within the same platform used for cultivation, imaging, environmental monitoring, and gas exchange measurements.

### 3.5. Imaging system

The imaging infrastructure of MiniBiosphere was designed to support repeated non-destructive observations of plant development during controlled environment experiments. Two imaging configurations have been implemented in separate platform units: MiniBiosphere Alpha employs four stationary cameras, while MiniBiosphere Beta incorporates a single camera mounted on an automated three-axis positioning system. The configurations were developed to address different experimental imaging requirements while retaining the general cultivation and environmental control architecture.

In both units a transparent acrylic barrier separates the imaging components from the humid cultivation atmosphere while preserving an optical path toward the plants. In MiniBiosphere Alpha, four cameras are mounted on a rigid framework above the cultivation chamber to provide overlapping coverage of the nine cultivation locations. Their positionings are selected to improve coverage and reduce limitations arising from the fixed plant arrangement. The stationary configuration is particularly suitable for repeated imaging from unchanged viewpoints. Maintaining a consistent geometric relationship between these devices and plant locations facilitates comparisons of plant development over time, especially in experiments involving repeated environmental treatments. The overlapping views also provide a basis for future investigations of plant geometry and three-dimensional reconstruction. Detailed calibration and validation of such reconstruction methods are outside the scope of the present study. Importantly, such a setup allows fast and simultaneous imaging of all plants.

MiniBiosphere Beta employs an alternative arrangement based on an automated XYZ manipulator located above the cultivation chamber. A single camera is installed in a custom housing attached to the movable platform. Stepper motors and lead-screw mechanisms provide controlled displacement along the X, Y, and Z axes. Limit switches define the permitted movement range. During an automated sequence, the manipulator moves it to a predefined position above a selected plant, acquires an image, and proceeds to the next programmed position. This arrangement allows the same optical configuration to be used sequentially across the cultivation locations. The movable architecture also enables researchers to modify acquisition height or select alternative sensor arrangements according to experimental requirements. This permits the use of larger, more detailed cameras, including in future hyperspectral options. This setup is rather slow and may introduce millimeter-level positioning inaccuracies compared to the four stationary units.

The two systems therefore offer different practical advantages. The stationary Alpha configuration prioritizes consistent viewpoints without mechanical repositioning, whereas the Beta configuration prioritizes flexibility in placement and optical instrumentation. Both architectures involve trade-offs: fixed setups may experience position-dependent occlusion and perspective effects, while movable imaging depends on manipulator positioning repeatability and requires sequential rather than simultaneous acquisition.

The imaging is used to obtain repeated measurements of visible plant development during cultivation. In the present study, images were analyzed using FIJI and Python-based OpenCV procedures to distinguish plant tissue from the surrounding background. A visible feature of the growth platform (air ventilation hole) known physical dimensions was used to convert the segmented image area into an real life size estimate of projected leaf area.

Projected leaf area represents a two-dimensional estimate of visible canopy coverage rather than total anatomical leaf surface area. The measurement may be influenced by leaf overlap, inclination, occlusion, and image perspective. Accordingly, image derived area measurements are treated as approximate developmental indicators and normalization factors rather than direct measurements of the complete photosynthetically active leaf surface. The lettuce validation experiment employed the stationary Alpha imaging configuration, with repeated image acquisition during the cultivation period.

The integration of imaging with environmental monitoring and CO₂ measurements allows plant developmental observations to be associated with the environmental conditions and gas exchange measurement periods of the same experiment. This capability provides a basis for future studies combining morphological and physiological responses without routinely transferring plants to separate analytical instruments.

## 4. Control, communication, and research data acquisition

The MiniBiosphere computing architecture separates embedded sensor and actuator interfacing, local instrument operation, network communication, and research data storage. This organization was adopted to permit autonomous operation of the local experimental hardware while allowing measurements to be retrieved by external computing systems for archiving, sharing, and subsequent analysis. The separation of sensing, experimental control, and data storage also provides a basis for future machine learning based control, where recorded environmental and plant response data could be used to adjust experimental settings according to defined research objectives.

### 4.1. Embedded sensing and actuator interfaces

The growth platform sensing electronics incorporate an Adafruit RP2040 Feather microcontroller and an ESP32-S3 development board interconnected through a USB serial interface. The embedded electronics provide interfaces for environmental sensors, watering related measurements, and communication with the terminal system. The principal atmospheric sensor is an Adafruit SCD-41 module, which reports CO₂ concentration, temperature, and relative humidity. The sensor is exposed to chamber air while remaining protected from direct water exposure. Internal air circulation reduces stagnant conditions around the sensing location, although the sensor measurements remain representative of the local sampling environment rather than an independently verified spatial average across the chamber.

A separate Adafruit AS7341 multispectral sensor provides measurements in several optical bands. The device includes channels centered approximately around 415, 445, 480, 515, 555, 590, 630, and 680 nm, in addition to broader white and near-infrared responses. These measurements can provide information about selected illumination conditions but cannot replace high resolution spectral characterization of the complete LED emission spectrum. Thus, machine still requires a external sensor validation to match on-board sensor reading to the verified real illumination values.

Soil moisture measurements are provided using Adafruit MPR121 capacitive sensing devices. Two copper electrodes are positioned externally around the individual cultivation containers, with comparable electrode geometries used between positions. The sensors are connected through the system’s I2C interface, which incorporates an Adafruit PCA9548A multiplexer to accommodate multiple peripheral devices.

Motor driven functions, including irrigation and gas handling pumps, are interfaced through DC motor control electronics based on TB6612 drivers and PCA9685 PWM controllers. The architecture provides individually addressable actuator outputs, allowing selected pumping functions to be operated according to programmed experimental schedules.

Additional hardware interfaces are implemented using RP2040-based Control FieldModules. These modules provide connections between the terminal computer and external sensing or actuator functions, including selected illumination and environmental control outputs. They are connected to the terminal through a USB or WiFi hotspot and are accessed by a software interface that exposes the relevant hardware functions to the instrument control environment.

### 4.2. Central server and distributed communication architecture

The MiniBiosphere control and data acquisition architecture is organized around a central server that provides the primary software environment for experimental operation, instrument monitoring, and research data management. Individual MiniBiosphere units contain local terminal computers and embedded controllers that interface with the physical hardware. This distributed arrangement separates experiment level control and data processing from the sensing and actuation functions implemented within each instrument.

The central server operates an Ubuntu Linux-based environment with containerized services managed through Docker. The principal software components include Home Assistant for experimental scheduling, visualization, and equipment management; a Mosquitto MQTT broker for communication with the instrument hardware; and RustFS for S3-compatible scientific data storage. Supporting services provide data acquisition, device interfaces, and administration of the software environment. The containerized deployment allows these components to be maintained or updated independently while providing a common operating environment for multiple instruments.

Home Assistant provides the main software interface for prescribing experimental settings, scheduling operations, and monitoring environmental measurements and actuator states across connected MiniBiosphere units. Communication between the central server and MiniBiosphere units is primarily implemented using the MQTT publish–subscribe protocol. The central Mosquitto broker receives telemetry messages from the connected instruments and distributes them to subscribing software services. Conversely, control instructions generated by the central software environment are transmitted through MQTT topics to the appropriate instrument interfaces. This arrangement allows measurement acquisition, visualization, logging, and experiment scheduling to use a common communication infrastructure without requiring dedicated connections between every software component and physical device.

Each MiniBiosphere unit retains a local terminal that interfaces with its embedded electronics and provides network connectivity to the central server. Growth platform sensors are connected to the local embedded control electronics, including the RP2040 and ESP32-S3 controllers, while the FieldModules provide interfaces to selected actuators and hardware functions. The terminal maintains the local hardware communication services required to exchange information between these devices and the server-based control environment.

In the current growth platform implementation, the ESP32-S3 transmits environmental measurements as structured JSON messages containing CO₂ concentration, temperature, and relative humidity. A previously implemented environmental topic is:

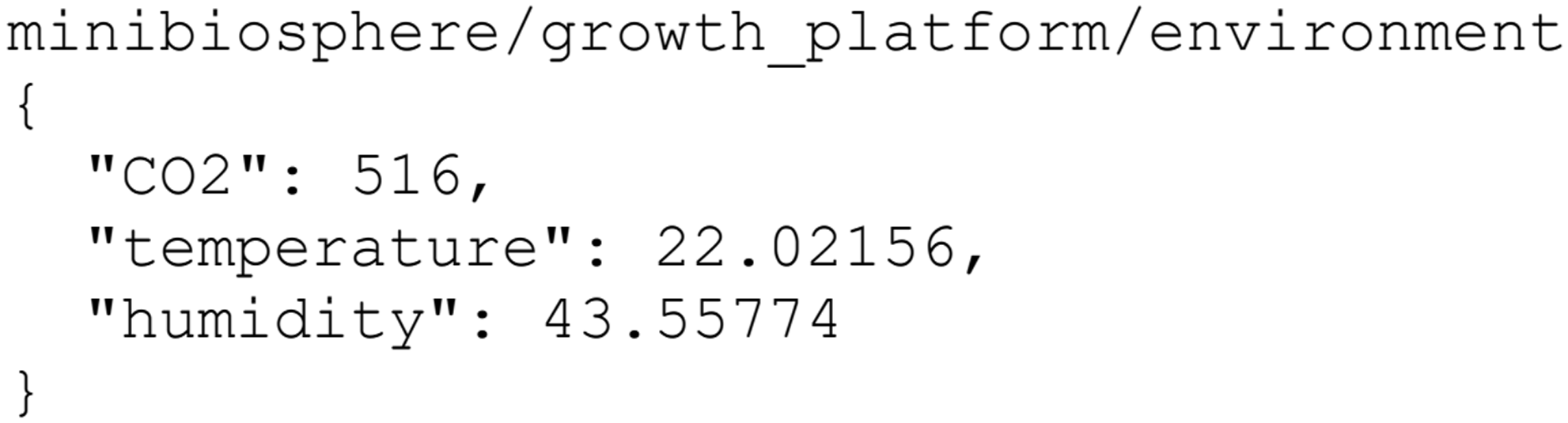

with additional messages containing light spectra and individual pot moisture. The environmental measurements are reported at 10 second intervals in the tested configuration.

Selected actuators are addressed through FieldModule MQTT topics. Each command identifies a hardware interface through its topic path, while the payload specifies the requested output value or control state. For example, the illumination interface supports numerical duty settings for selected PWM outputs, whereas other functions use binary states or structured commands containing multiple actuator settings. The central server can therefore issue commands to the connected instrument without requiring the research application to communicate directly with the underlying hardware interface. It can be altered with MQTT command as such:

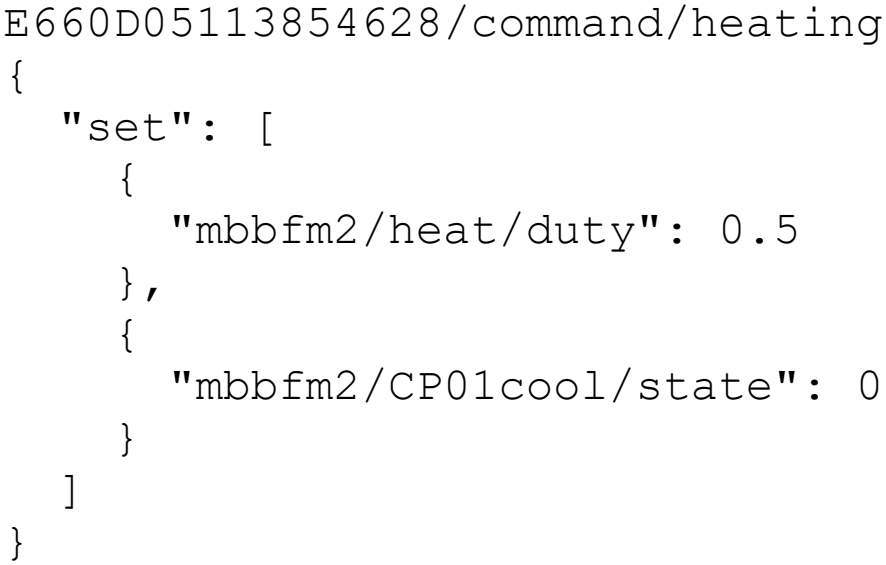

The centralized architecture is designed to support multiple MiniBiosphere units within the same research installation. Individual instruments can be identified through their configured hardware and communication interfaces, allowing the experimental software to associate sensor measurements and actuator commands with the appropriate unit. The arrangement also provides a basis for extending the number of connected experimental instruments without requiring an independent complete data management server for each one.

### 4.3. Local terminal, wireless network, and maintenance access

Each MiniBiosphere instrument local terminal computer provides connectivity to the embedded hardware and a simplified interface for routine operation. The terminal is not intended to function as the principal scientific database or experiment management server. Instead, the main experimental programs, recorded measurement streams, and server-side control services are managed through the central server computing infrastructure.

The local terminal provides a display interface for viewing selected operating parameters and requesting basic adjustments, such as changes to environmental setpoints. These local interactions complement the central control environment, allowing researchers to perform routine operations at the instrument itself. The central server remains the principal software environment for managing experimental settings, distributing control instructions, and recording the corresponding observations.

In addition to its connection to the laboratory network, the terminal operates a dedicated local Wi-Fi access point. Compatible embedded controllers, including the growth platform ESP32-S3 devices, are connected to this wireless network without requiring individual access to the institution’s general wireless infrastructure. The terminal also provides the local USB interfaces used by the FieldModules and other connected hardware.

The local wireless network is additionally intended to support independent technical maintenance. Authorized service personnel can connect a laptop directly to the terminal’s Wi-Fi access point and use authenticated local administration interfaces to inspect system configuration, communication services, logs, and the status of connected hardware devices. This provides access to the instrument’s local technical components without requiring the service technician to obtain an institution routed SSH connection or direct administrative access to the university’s protected laboratory network.

The distinction between local instrument maintenance and institutional server administration is deliberate. Access through the terminal’s wireless network or direct cable connection is intended for diagnosis and servicing of MiniBiosphere hardware and local communication services, whereas administration of the central server, scientific storage, and institutional network connections remains the responsibility of the hosting research facility.

The local wireless and institutional network interfaces can be managed according to the host organization’s security requirements. Direct maintenance access therefore does not imply unrestricted access to the central server or the institution’s internal network. This arrangement is intended to simplify deployment and technical support across research facilities operating under different network policies.

### 4.4. Centralized data acquisition and RustFS storage

The research data infrastructure is located on the central server rather than on the individual MiniBiosphere terminals. This arrangement separates the acquisition and management of scientific measurements from local hardware operation and provides a common storage environment for the connected instruments. Environmental sensor data and supported FieldModule reports are transmitted through MQTT to the central communication infrastructure. Home Assistant uses selected measurements and states for monitoring, visualization, and experimental control, while dedicated acquisition services can subscribe to the relevant MQTT topics for scientific data recording.

A Python-based MQTT acquisition service processes selected telemetry streams by receiving the published messages, associating them with reception timestamps, and writing structured records in JSON Lines format. The resulting files are transferred to RustFS through its S3-compatible application programming interface. This provides an object-based archive of experimental measurements that can be accessed independently of the Home Assistant user interface. RustFS serves as the central object-storage component for experimental data rather than as a replacement for the Home Assistant recorder database. The recorder maintains operational entity histories and supported control events, whereas the object-storage system accommodates exported telemetry, experimental records, images, and other scientific data products where configured. The separation permits research datasets to be accessed by external analysis software without requiring direct access to the instrument control interface.

The server-based approach also allows data management responsibilities to be assigned to the hosting institution. In university and research laboratory installations, the local technical authority, such as designated laboratory IT personnel or an authorized laboratory technician, can be responsible for server deployment, storage capacity, access permissions, backups, and data retention policies. The instrument supplier or external service technician can consequently focus on the MiniBiosphere hardware and local terminal configuration without requiring general administrative access to the institution’s research-data infrastructure. This architecture supports research installations containing multiple MiniBiosphere units and allows data management infrastructure to be adapted to the computational resources and security policies of the hosting organization.

### 4.5. Research data access and future development

For research institutions operating a shared experimental data infrastructure, an important consideration is the management of access to stored datasets. RustFS supports configurable access policies and separate storage areas, allowing complete experimental archives to remain restricted while selected or processed datasets are made available through curated collections. For example, authorized laboratory personnel may access the full experimental archive, whereas collaborators can be granted read-only access to designated curated datasets without obtaining access to unrelated measurements. Separate RustFS user accounts can also be granted write access restricted to their own storage buckets, without permission to modify or delete the original experimental archive. Access policies can further exclude unrelated operational measurements, such as cooling-system flow data, when collaborators require access only to selected research results. This arrangement facilitates data sharing between research groups while allowing the hosting institution to manage permissions according to its research data policies.

The same centralized infrastructure also provides a foundation for ongoing development of adaptive experimental control. In particular, AI-assisted and model-based approaches capable of analyzing physiological and environmental measurements and dynamically adjusting illumination, temperature, CO₂ availability or other experimental parameters are currently under development and testing. These extensions are intended to expand MiniBiosphere’s research capabilities, while their validation remains outside the scope of the present study.

To facilitate reproducible deployment across research institutions, standardized commissioning and characterization protocols in form of the easy-to-follow instructions are being developed, covering environmental sensor calibration, illumination measurements, chamber CO₂ fitting, and connection to the network servers.

## 5. Platform validation experiment using lettuce

A plant-growth experiment was conducted to evaluate the baseline performance of the MiniBiosphere platform. The experiment was designed to determine whether the integrated system could: 1) maintain controlled cultivation conditions, 2) continuously record environmental and actuator data, 3) acquire plant images for non-destructive estimation of projected leaf area, and 4) detect changes in whole-chamber CO₂ exchange associated with controlled changes in illumination intensity.

The experiment was intended as an engineering and operational validation of the integrated platform rather than as a replicated physiological comparison of lettuce responses to different light treatments.

### 5.1. Plant material and cultivation conditions

Lettuce plants (*Lactuca sativa* L.) were germinated under 12/12h light conditions. Three weeks after sowing, seven plants were transferred to the MiniBiosphere growth chamber. The plants were cultivated in plastic black pots (6 cm top diameter, 4.5 cm height) containing soil + vermiculite mix (2:1). Irrigation was provided through the chamber irrigation system.

Plants were exposed to a 12 h light/12 h dark photoperiod, with the light period extending from 8:00 to 20:00. The chamber air-temperature setpoint was maintained at 22°C during day and 18°C during night. The relative humidity setpoint was 65% with exception during the CO₂ assimilation measurement when we allowed it to rise as air pumps were turned off. The atmospheric CO₂ concentration outside the sealed measurement periods was maintained at 1700 ppm.

The spectral composition of the illumination was kept constant throughout the experiment, with the six non-UV spectral channels (blue, green, red, deep-red, far-red, and white) operated at the same relative PWM duty percentage. Only the overall illumination duty setting was changed between experimental days, while the relative proportions of the commanded channel settings remained unchanged.

### 5.2. Experimental design

The validation period consisted of five consecutive measurement days with plants in the chamber, followed by two background measurement days after the plants had been removed. During the five plant-measurement days, the daytime illumination level was set to 30%, 40%, 60%, 80%, and 40% of the maximum system output, respectively. The return to 40% illumination on the fifth day was included to determine whether the measured chamber response followed the change in illumination rather than only the progressive increase in plant size during the experiment.

The illumination delivered at the plant cultivation level was independently characterized using a SpectraPen LM 500 spectroradiometer (Photon Systems Instruments, Czech Republic), as described in Section 6.1 (Fig. 6). For the illumination configuration used during the lettuce experiment, measured photon flux densities were 109, 152, 246, and 371 µmol m⁻² s⁻¹ at 30%, 40%, 60%, and 80% lamp duty, respectively. The corresponding baseline corrected electrical power consumption of the illumination system was 50.4, 66.9, 104.9, and 158.9 W, as determined by separate electrical measurements (Table 4). These measurements establish the actual illumination levels and associated technical requirements of the programmed treatments rather than relying exclusively on the lamp duty settings.

**Table 3.** Environmental setpoints, control actions, and scheduled treatments applied during the lettuce validation experiment.

| **Controlled variable** | **Sensor input** | **Setpoint** | **Control action** | **Actuator** | **Control type** | **Changed during experiment** |
|---|---|---|---|---|---|---|
| air temperature | temperature sensor | 18/22 | PID heating if below threshold, cooling if above | 400 W heater with fan | threshold | no |
| relative humidity | relative humidity sensor | 65 | air replacement when humidity above setpoint, air block if below threshold | pumps delivering and removing air from growth platform | threshold | yes |
| CO<sub>2</sub> | CO<sub>2</sub> sensor | 1700 | CO<sub>2</sub> injections when concentration below setpoint | external CO<sub>2</sub> supply mixer and gas pumps | threshold | yes |
| irrigation | not applicable | 09:00 | pot water provided for 1 minute of pump action, water removed at the end of the day | peristaltic pot pumps | scheduled | no |
| photoperiod | internal clock | 08:00 – 20:00 | lamps switched on/off according to schedule | LED illumination system | scheduled | no |
| lamp intensity | experimental schedule | 30%, 40%, 60%, 80%, 40% | duty cycle set according to the validation day | LED illumination system | scheduled | yes |

**Table 4.** Measured electrical power consumption at different lamp duties. Spectral channels operated individually across all 16 lamp units. The electrical power recorded at 0% duty represents the baseline consumption of the illumination subsystem. All values are already after correction by subtracting baseline measured 4.6 W at 0% lamp duty; 6 channels correspond to all available channels without UVA and UVB. Measurements refer to the illumination system and not to the electrical power consumption of the complete MiniBiosphere platform.

| **Lamp duty<br>[%]** | **6 channels<br>[W]** | **Blue<br>[W]** | **Green<br>[W]** | **Red<br>[W]** | **Deep Red<br>[W]** | **Far Red<br>[W]** | **White<br>[W]** |
|---|---|---|---|---|---|---|---|
| **10** | 12.9 | 2.6 | 1.6 | 1.9 | 2.7 | 2.9 | 2.4 |
| **20** | 29.9 | 6.1 | 3.7 | 5.4 | 6 | 7.5 | 5.9 |
| **30** | 50.4 | 8.9 | 4.9 | 8.4 | 9.1 | 12.1 | 9.1 |
| **40** | 66.9 | 12.1 | 7 | 11.4 | 11.9 | 16.2 | 12.6 |
| **50** | 82.7 | 15.6 | 9 | 14.9 | 15.5 | 20 | 15.5 |
| **60** | 104.9 | 20.7 | 11 | 19.1 | 20.2 | 25.1 | 19.9 |
| **70** | 134 | 26.5 | 14.1 | 24.4 | 25 | 30.6 | 25.6 |
| **80** | 158.9 | 33.7 | 17.1 | 31.1 | 30.5 | 36.1 | 32 |
| **90** | 185.9 | 40.5 | 20.2 | 37.2 | 35.4 | 41.6 | 38.7 |
| **100** | 216 | 49.4 | 23.2 | 44.4 | 42.7 | 47.9 | 46.6 |

During the two subsequent background-measurement days, the illumination level was maintained at 40% of maximum output. The plant pots, moist substrate, irrigation tubing, sensors, and other internal chamber components remained in their experimental positions so that non-plant CO₂ exchange and chamber background effects could be quantified under a configuration comparable with the plant measurements.

Environmental variables and actuator states were recorded continuously throughout the experiment. The following variables were logged: air temperature, relative humidity, CO₂ concentration, lamp duties, operating time of pumps. Data were recorded at an interval specific for each sensor (variable between few times per second to few times per minute, plus some actuators report only when change did occur in first place) and stored in local storage of Home Assistant in the RaspberryPi computing unit. Data were copied after the experiment to the long-term secure storage allowing researchers to access data from their computers for analysis. The environmental-control thresholds used during the experiment are summarized in Table 3. To characterize environmental regulation during the validation experiment, recorded air temperature and relative humidity were compared with their corresponding programmed setpoints or control ranges. CO₂ concentration was evaluated separately during cultivation and sealed gas exchange measurement intervals, since concentration changes during the latter were intentionally induced for chamber-level uptake estimation.

To illustrate the environmental monitoring and regulation performance of MiniBiosphere during the validation experiment, the measured CO₂ concentration, air temperature, and relative humidity were compared with their corresponding programmed setpoints or control thresholds over a selected 24-hour period (Supplementary Figure S2). The recorded illumination duty was included to demonstrate the relationship between the experimental lighting schedule and the chamber environmental conditions. The measurements illustrate the operation of the integrated monitoring and control systems, including transient deviations from the prescribed environmental settings.

### 5.3. Plant imaging and projected leaf area estimation

Images of the plants were acquired once per day at approximate time 12:20 using the stationary four-camera imaging system described in Section 3.5. Image acquisition was performed at approximately the same time each day to reduce variation caused by differences in plant orientation and diurnal leaf movement.

Plant tissue was separated from the chamber background using the Python and OpenCV image-processing workflow described in Section 3.5. A chamber feature of known physical area was used as a spatial reference to convert segmented image pixels into projected leaf area. For each plant position, the image from the camera providing the most direct overhead view was used to minimize perspective distortion.

The resulting values represent two-dimensional projected leaf area rather than total anatomical leaf surface area. The method may therefore be affected by leaf overlap, leaf angle, occlusion, and residual perspective distortion. Projected leaf area was used to normalize the whole-chamber CO₂-exchange measurements and was expressed in m².

### 5.4. Sealed-chamber CO₂-exchange measurements

During each measurement cycle, the inner chamber was isolated from external gas exchange for a total period of 30 min. Internal air circulation was kept by constantly operating internal fan to reduce spatial variation in CO₂ concentration.

The first 10 min of each sealed period were treated as a stabilization interval. This interval allowed the chamber atmosphere to mix and reduced the influence of short-term sensor fluctuations caused by chamber closure and air circulation. CO₂ concentration was then recorded at the beginning and end of the subsequent 20 min measurement interval.

The decrease in chamber CO₂ concentration was converted into a molar CO₂ exchange rate using the ideal gas relationship:

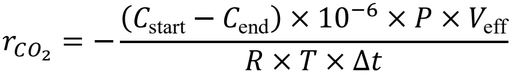

*r*_CO₂_ whole-chamber CO₂ uptake rate [mol s^-1^]

*C*_start_ CO₂ concentration at the beginning of the measurement interval [ppm]

*C*_end_ CO₂ concentration at the end of the measurement interval [ppm]

*P* atmospheric pressure [Pa]

*V*_eff_ effective gas volume of the sealed chamber [m^3^]

*R* universal gas constant [8.314 J mol^-1^ K^-1^]

*T* chamber air temperature [K]

Δ*t* duration of the measurement interval [s]

The geometrical volume of the inner chamber was 31.36 L. Actual volume increases by volume of empty pot holders 9x 89.5 mL resulting in total volume being 32.17 L. The effective gas volume used in the calculation was 31.54 L after accounting that only 7 pots were in use during this experiment and 2 were empty (31.36 + 2 × 0.0895). Atmospheric pressure was assumed to be constant 101,300 Pa to be value during the calculations. Air contained within the substrate pore spaces was not separately quantified and was neglected in this approximation.

The CO₂ concentration was measured using an Adafruit SCD-41 board. The sensor has a specified CO₂ measurement range of 400–5000 ppm. Within the 1001–2000 ppm range relevant to the present experiment, its manufacturer-specified accuracy is ±(50 ppm + 3% of the measured value), and its typical response time is 60 s. The sensor applies on-chip compensation based on its integrated temperature and relative-humidity measurements. No externally measured atmospheric-pressure value or installation altitude was supplied to the sensor; therefore, its default pressure value of 101,300 Pa was used for internal pressure compensation.

### 5.5. Background correction

Background CO₂ exchange measurements were conducted after the plants had been removed from the chamber. The pots containing the soil mixture and all remaining experimental components were left in place. The background measurements used the same chamber-sealing duration, 10-minute stabilization period, 20-minute measurement interval, and air-circulation settings as the measurements conducted with plants present. Illumination was maintained at 40% of the maximum duty during the background measurements.

To characterize physical background CO₂ loss independently of plant-associated gas exchange, three additional zero-plants chamber measurements were performed. In each measurement, the chamber CO₂ concentration was initially increased to approximately 5000 ppm and subsequently monitored during its decline. The average CO₂ loss rate was determined across successive 100 ppm concentration intervals, producing a concentration dependent physical leak correction curve over the analyzed range of 600–3000 ppm. The measured background loss decreased with declining CO₂ concentration, from 3.1 ppm min⁻¹ at 3000 ppm to 1.5 ppm min⁻¹ at 2000 ppm, 1.2 ppm min⁻¹ at 1700 ppm, and 0.1 ppm min⁻¹ at 600 ppm; all when outside environment CO₂ concentration was recorded to be approximately 500 ppm. These measurements provided an independent characterization of physical CO₂ loss and demonstrated that its contribution to the chamber CO₂ balance depends on the difference between internal and external CO₂ concentrations. The concentration dependent physical CO₂ background loss measurements are presented in Supplementary Figure S1. This characterization may also provide an approximate reference for estimating physical CO₂ background loss in future experiments where directly matched background measurements are unavailable or impractical, although the influence of different environmental conditions, chamber configurations, and additional CO₂ sources such as substrate respiration must be considered.

The background measurements performed with the substrate present represented the combined effects of non-plant CO₂ exchange, physical chamber leakage, and possible sensor related variation. These measurements were used directly to correct the observed CO₂ exchange rates obtained with plants present. Since the substrate containing background measurements already included physical CO₂ loss, no additional correction using the empty chamber leakage measurements was applied to the plant CO₂ uptake rates. The separate empty chamber measurements were retained as an independent characterization of concentration dependent physical CO₂ loss and as a reference for future experiments where directly matched background measurements may be unavailable. When the physical leakage contribution is equivalent in plant containing and plant-free measurements, the correction can also be expressed by separately subtracting the same physical loss from both observed rates. The two leakage terms then cancel algebraically, giving the same result as direct subtraction of the substrate containing background. This equivalence is illustrated by the following expression:

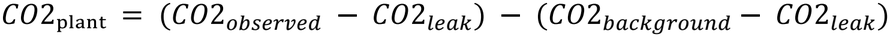

Because the substrate containing background measurements were performed only at 40% illumination and only after completion of the plant experiment, their application to the other experimental days assumes that non-plant biological CO₂ exchange remained sufficiently comparable between measurement conditions. The separate empty chamber experiment provides a concentration dependent characterization of physical CO₂ loss, providing no need to assume constant CO₂ leak values. However, this characterization does not eliminate uncertainties associated with substrate respiration, chamber mixing, sensor performance, or possible differences between experimental conditions.

### 5.6. Leaf-area normalization

The background-corrected whole-chamber CO₂ uptake rate was divided by the total projected leaf area, expressed in square meters, to obtain the CO₂ uptake rate per unit projected leaf area. Because the chamber uptake rate was initially calculated in mol CO₂ s-1, the resulting value was multiplied by 1,000,000 to convert moles to micromoles. The final projected-area-normalized assimilation rate was therefore expressed in µmol CO₂ m-2 s-1.

### 5.7. Data analysis

The validation analysis was descriptive. Environmental time series were inspected to evaluate system operation and variation around the selected control setpoints. Whole-chamber and projected-area-normalized CO₂-exchange rates were compared across the sequential illumination settings. The total projected leaf area increased from 252 to 332 cm² during the five-day experiment and is presented alongside the CO₂ exchange rates in Figure 5.

**Figure 5.**
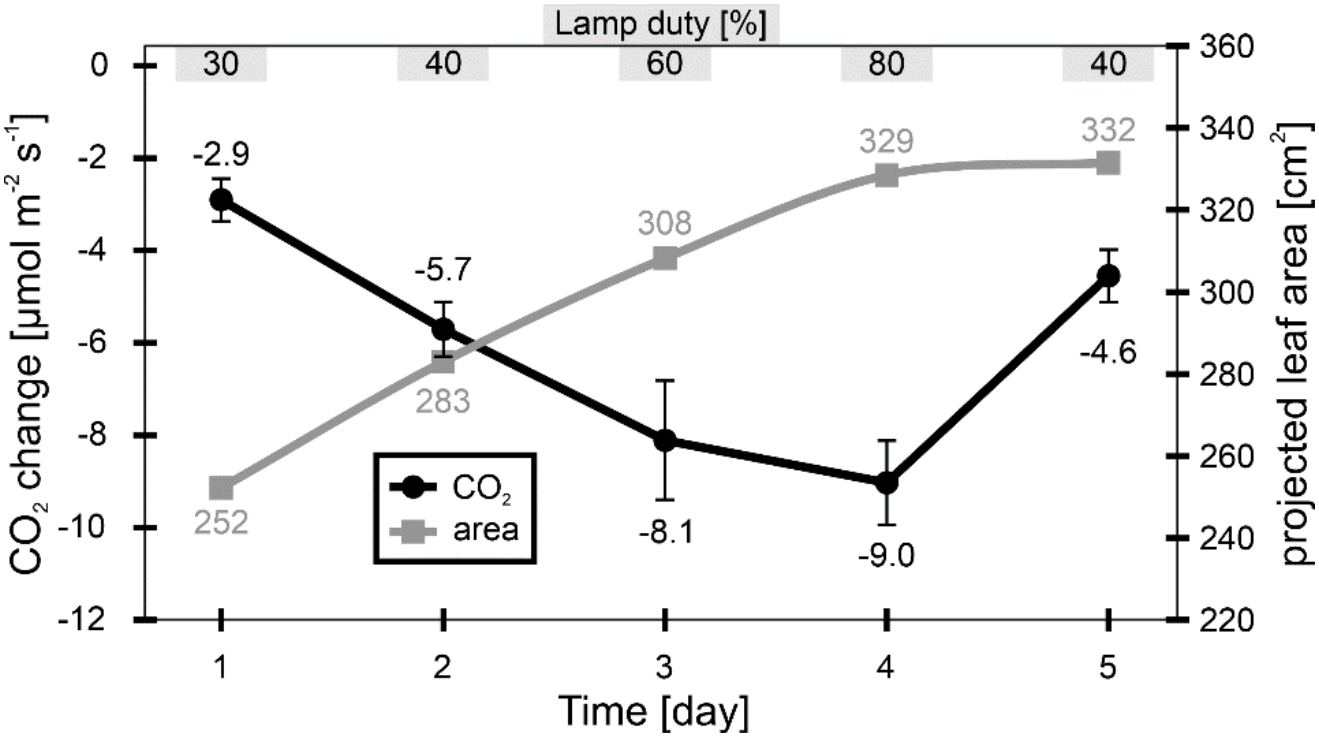
Changes in CO₂ exchange rate and total projected leaf area under different illumination settings in the MiniBiosphere growth platform. CO₂ exchange rates (µmol m⁻² s⁻¹) recorded over five consecutive days at varying programmed lamp power duty (30%, 40%, 60%, 80%, and 40%, respectively). Black circles represent mean CO₂ exchange rates, while vertical error bars indicate the standard deviation of three measurements per day (n = 3). Negative values indicate net CO₂ uptake. Grey squares indicate the total projected leaf area of the seven plants, measured daily and displayed on the secondary y-axis (cm²). CO₂ exchange rates were corrected using plant-free background measurements obtained with the pots, moist substrate, and remaining chamber components in place, as described in Section 5.5. The concentration-dependent physical CO₂ loss was independently characterized using empty chamber measurements (Supplementary Figure S1).

**Figure 6.**
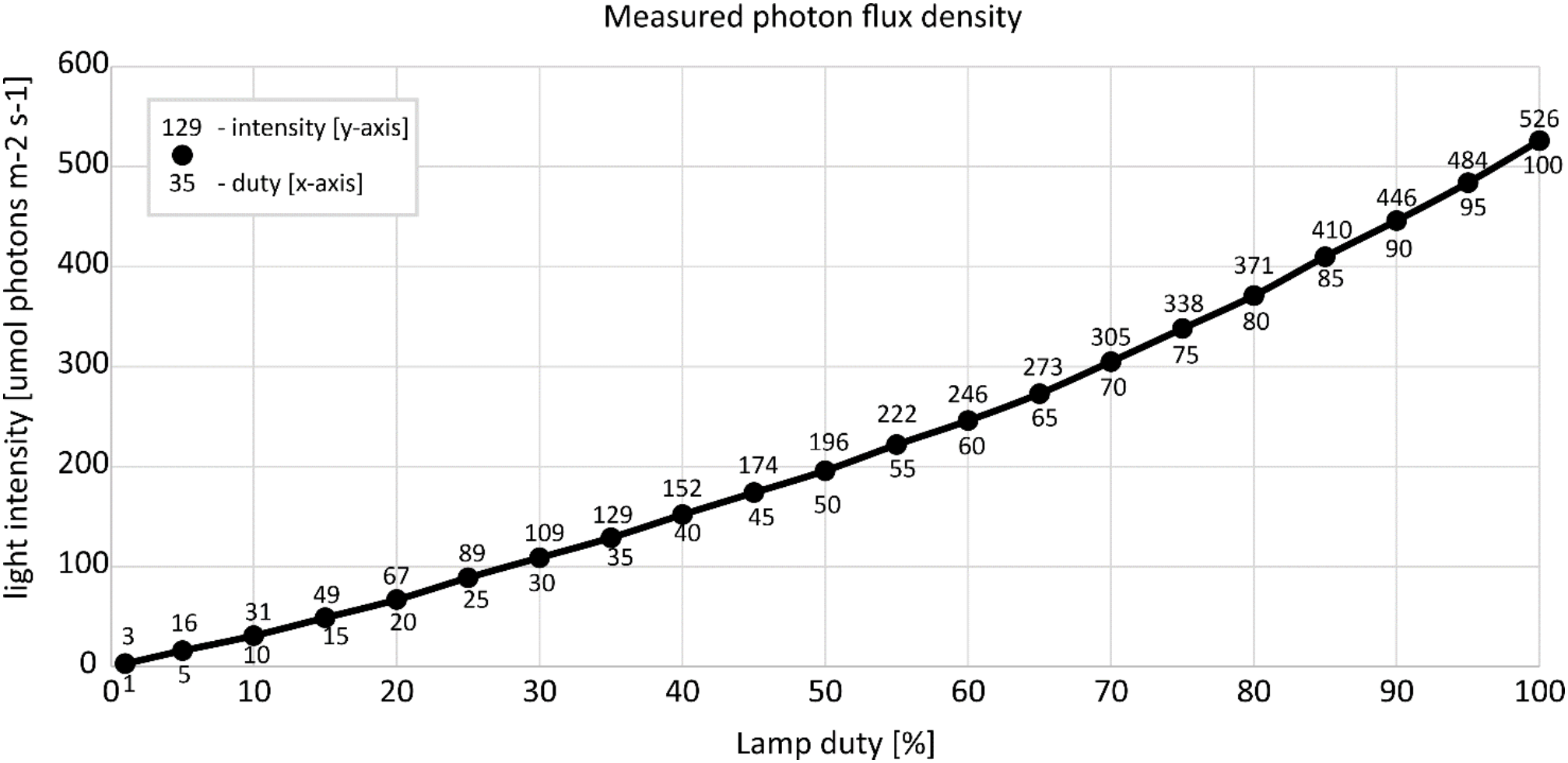
Measured photon flux density of the combined six-channel illumination system at different lamp duties. Measurements were performed using a SpectraPen at the plant cultivation level, with the growth platform plastic cover positioned above the sensor to reproduce the optical conditions during cultivation. All six non-UV spectral channels were operated at matching lamp duties. Values represent the photon flux density registered by the attached light sensor under the tested illumination configuration.

Because each illumination level was applied during only one experimental day and the treatments were not independently replicated or randomized, the observed differences were interpreted as a baseline demonstration of platform sensitivity rather than as definitive estimates of lettuce light-response physiology. No inferential statistical comparison among illumination levels was performed.

The main validation outcomes were: continuity of environmental and actuator data logging, maintenance of chamber conditions, successful acquisition of projected leaf area data, detection of whole chamber CO₂ exchange, and observation of changes in CO₂ uptake following controlled changes in illumination intensity.

## 6. Electrical power and photon output characterization of the illumination system

In addition to the lettuce operational validation, the illumination subsystem was characterized independently to determine its electrical requirements and photon output under different lamp settings. These measurements were performed separately from plant cultivation and were used to characterize the technical requirements of experimental illumination treatments. The electrical measurements were further used to develop and validate an empirical model for predicting power consumption under different spectral channel combinations.

### 6.1. Illumination measurement and prediction-model methodology

The electrical power consumption of the MiniBiosphere illumination system was measured using the complete 16-unit lamp assembly. Measurements were performed for the six non-UV spectral channels operating together and for each individual spectral channel, at lamp duties between 10% and 100%. A separate measurement at 0% duty established the baseline electrical power consumption of 4.6 W, which was subtracted from the recorded values to determine the additional power required for illumination.

Photon flux density was measured using the SpectraPen at the plant cultivation level, with the plastic cover of the growth platform positioned above the sensor to reproduce the optical conditions experienced by plants during cultivation. The six non-UV spectral channels were operated together at matching lamp duties. The corresponding electrical power and photon flux density measurements were used to calculate a power-to-photon-flux-density coefficient for the combined illumination system. The instrument provided wavelength resolved measurements, with the exported spectral data covering approximately 324–792 nm. The electrical data represent the power consumption of the illumination system and exclude the requirements of other MiniBiosphere components, including heating, cooling, irrigation, air circulation, and computing equipment.

To extend the electrical characterization beyond the directly measured lamp settings, an empirical model was developed to estimate the electrical power consumption of the illumination system for different combinations of spectral channel duties. The model was constructed using the individual channel measurements presented in Table 4 and additional measurements of the complete Pixel bar lamps operated with different combinations of the six (non-UV) spectral channels. For each channel, the relationship between lamp duty and baseline corrected electrical power was obtained by linear interpolation between the measured values, with zero additional electrical power assigned at 0% duty. The contributions of the six channels were then summed to obtain an initial estimate of the electrical requirements of a selected spectral combination.

Because the combined electrical power consumption was not equal to the sum of the individually measured channel powers, an additional quadratic correction was fitted using measurements of mixed channel configurations. A total of 39 mixed-channel measurements were included in model calibration. The resulting model was evaluated using leave-one-out cross-validation. In addition, ten separate mixed channel configurations were reserved for blind validation.

### 6.2. Electrical power and photon output characterization

The measured electrical power consumption increased with lamp duty, reaching 216.0 W at 100% when all six non-UV channels were operated together. For the lamp duties applied during the lettuce validation experiment, the corresponding baseline corrected electrical power consumption was 50.4, 66.9, 104.9, and 158.9 W at 30%, 40%, 60%, and 80% duty, respectively. Measurements of individual spectral channels also demonstrated differences in their electrical requirements. At 100% lamp duty, the highest measured consumption was observed for the blue channel (49.4 W), followed by far-red (47.9 W), white (46.6 W), red (44.4 W), deep-red (42.7 W), and green (23.2 W).

Photon flux density increased with lamp duty, reaching 526 µmol m⁻² s⁻¹ at 100% (Figure 6). At 30%, 40%, 60%, and 80% lamp duty, measured photon flux densities were 109, 152, 246, and 371 µmol m⁻² s⁻¹, respectively. These values provide a direct characterization of the illumination delivered at the plant cultivation level rather than relying only on the programmed lamp duty percentages. Additional measurements of photon flux density for the individual spectral channels at different lamp duties are provided in Supplementary Table S1.

To relate electrical power consumption to the delivered photon flux density, a power-to-photon-flux-density coefficient was calculated by dividing the measured baseline corrected electrical power by the corresponding measured photon flux density. The resulting coefficient describes the electrical input required to produce one unit of measured photon flux density under the tested illumination configuration and measurement geometry. For the combined six-channel illumination, the coefficients were 0.462, 0.440, 0.426, and 0.428 W per (µmol m⁻² s⁻¹) at 30%, 40%, 60%, and 80% lamp duty, respectively. At 100% duty, the coefficient was 0.411 W per (µmol m⁻² s⁻¹). These values provide a comparative parameter for the tested lamp settings, but do not represent a complete electrical-to-optical conversion efficiency.

### 6.3. Prediction of illumination electrical power from spectral channel settings

For a selected illumination configuration, the initial electrical power estimate S is calculated as the sum of six individual channel contributions. Each contribution is obtained by linear interpolation of the corresponding baseline corrected measurements presented in Table 4, using the programmed lamp duty of that channel. The total electrical power consumption of the illumination system is then predicted using the following equation:

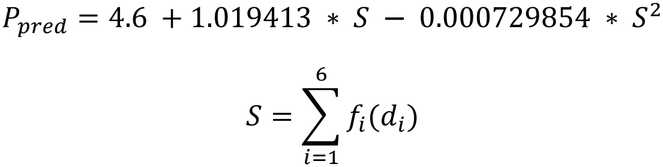

Where S is the sum of the six individually interpolated, baseline corrected spectral channel power contributions, and each contribution is determined from the corresponding channel measurements in Table 4 at the selected lamp duty. The predicted power includes the measured 4.6 W illumination subsystem baseline and does not represent the total electrical consumption of MiniBiosphere.

For the calibration measurements, the model achieved a mean absolute error of 0.99 W, while leave-one-out cross-validation resulted in a mean absolute error of 1.09 W and a root mean squared error of 1.41 W. To evaluate prediction accuracy independently of the fitting procedure, the final model was tested against ten additional mixed-channel configurations whose electrical power measurements had not been used during calibration. The resulting blind validation produced a mean absolute error of 1.53 W and a root mean squared error of 2.05 W, with a maximum absolute error of 4.00 W and a coefficient of determination (R²) of 0.9919 (Fig. 7). The mean absolute percentage error was 1.58%.

**Figure 7.**
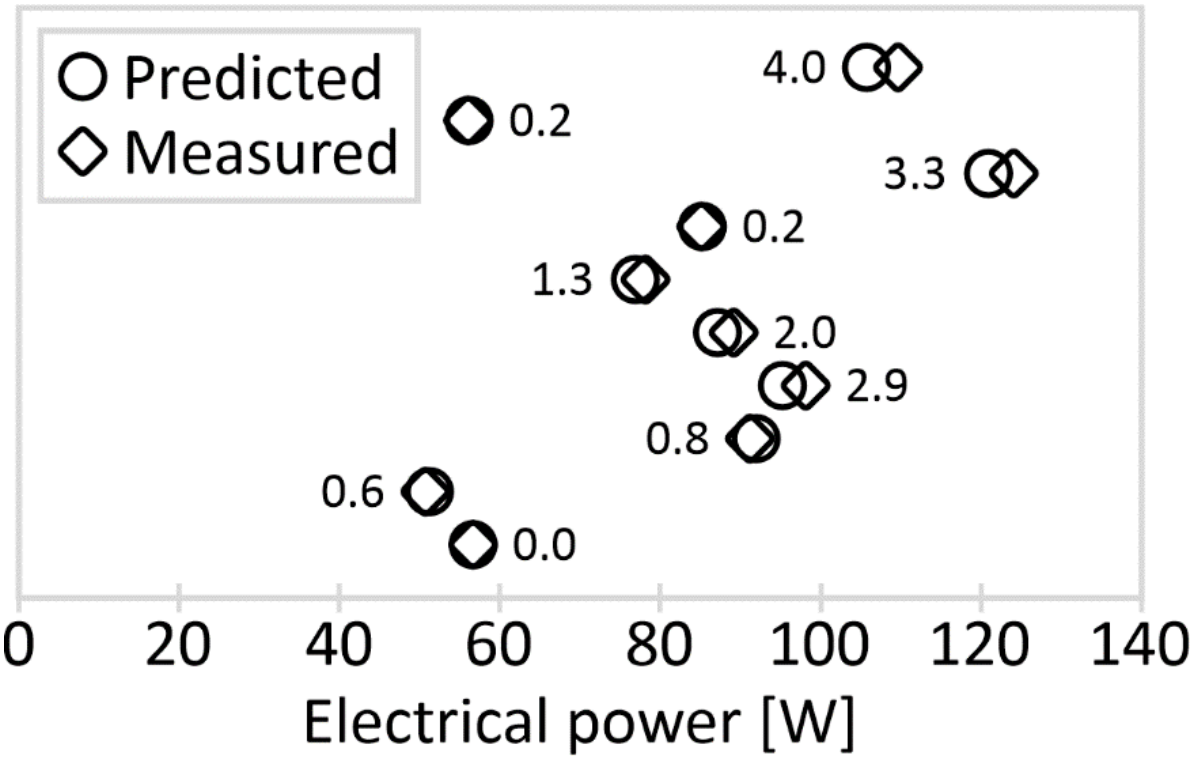
Comparison of predicted and measured electrical power consumption of the MiniBiosphere illumination system for ten independently validated spectral channel configurations. Predictions were obtained using the empirical model developed from individual channel and mixed-channel electrical measurements. The blind validation configurations were not used during model calibration, and their measured power values were revealed only after the predictions had been established. Numbers next to points show absolute power difference (in Watts [W]) between predicted and measured datapoints. The resulting mean absolute prediction error was 1.53 W, with R² = 0.9919.

These results demonstrate that the measured electrical characteristics of the individual channels, together with an empirically determined correction, can be used to estimate the power consumption of the combined illumination system for previously unmeasured channel settings. The predictions are specific to the tested lamp assembly and electrical configuration, and their accuracy outside the evaluated range of spectral combinations and electrical loads remains to be established.

Despite the good agreement between predicted and measured electrical power during blind validation, the model should be considered a tool for approximate estimation and experimental planning rather than a replacement for direct measurements. For experiments where electrical power consumption is an important research parameter, we strongly recommend measuring the actual power consumption of the selected spectral channel combination using a power meter. This is particularly important for unusual or previously unvalidated lamp duty settings, where the accuracy of the model cannot be assumed.

The measured electrical and photon output characteristics can now be considered alongside the chamber CO₂ uptake responses obtained during the lettuce validation experiment. This enables comparison of biological responses with the measured technical requirements of the corresponding illumination settings. However, the electrical characterization was performed independently of the plant experiment, and the biological measurements were obtained during sequential, non-replicated treatments. Consequently, the present study provides an initial quantitative connection between plant response and illumination energy demand rather than a definitive determination of photosynthetic energy efficiency. Furthermore, the reported electrical power values characterize only the illumination system and do not include the requirements of the remaining MiniBiosphere equipment.

## 7. Discussion

Although existing research platforms have substantially advanced controlled cultivation, plant phenotyping and physiological measurements, combining these capabilities with equipment related observations within a single experimental workflow remains an important systems design challenge. MiniBiosphere was developed to address this challenge by integrating programmable environmental treatments, repeated plant imaging, intermittent CO₂ measurements, and equipment monitoring within a laboratory scale research platform. This arrangement offers opportunities to investigate plant development and physiological responses throughout cultivation while retaining access to plants for conventional sampling and additional analyses.

One of the main motivations behind MiniBiosphere is the possibility of bringing research questions related to controlled environment agriculture into conventional plant research laboratories. Improving the energy efficiency and sustainability of CEA requires not only further development of technical equipment, but also better use of knowledge obtained from fundamental studies of plant physiology and environmental responses. MiniBiosphere provides an experimental platform where hypotheses developed in plant research can be investigated under defined cultivation conditions, while the technical requirements of producing these conditions are also characterized. At the core of this platform’s philosophy is the exploration of the “equipment to environment to plant” interaction space. This approach can support the development and evaluation of cultivation strategies that aim to reduce energy demand, improve plant performance, and use resources more efficiently before their potential application in larger CEA facilities.

The modular architecture of MiniBiosphere also provides opportunities to develop and evaluate additional sensing technologies under controlled cultivation conditions. New sensors can be integrated alongside the existing environmental, imaging, and gas exchange measurements, allowing their responses to be investigated in relation to prescribed experimental treatments. The resulting datasets may also support the development and evaluation of computational models, including machine learning approaches for investigating relationships between environmental conditions, equipment operation, and plant responses.

Another important motivation behind the development of MiniBiosphere is to provide an experimental platform for adaptive environmental control, including machine-learning and artificial-intelligence-assisted approaches informed by environmental measurements and plant physiological responses. This architecture facilitates laboratory-scale exploration of AI-driven microclimate optimization within controlled-environment agriculture (CEA). It is important to note that while the development of this automated, closed-loop AI feedback system is currently underway, its deployment and software validation remain outside the scope of the present study. Beyond the development of adaptive cultivation strategies, the platform could also support comparative studies of plant genotypes, including genetically modified plants, under prescribed environmental treatments. Combined imaging, environmental monitoring, and gas exchange measurements may provide complementary observations for investigating how genetic differences influence plant growth and physiological responses.

The lettuce validation experiment demonstrated the coordinated operation of the cultivation, environmental monitoring, imaging, and chamber level CO₂ measurement systems. The observed CO₂ uptake increased across the sequential illumination settings from 30% to 80% lamp duty and subsequently decreased when illumination was returned to 40%. This pattern is consistent with changes in plant carbon exchange associated with illumination intensity and demonstrates the ability of the integrated system to detect differences between experimental conditions. However, because the illumination treatments were applied on consecutive days, the influence of plant development, acclimation, and other time dependent factors, although unlikely, cannot be excluded.

Moreover, the relationship between illumination intensity and measured assimilation was not fully linear in the validation trials. Assimilation increased strongly between 30% and 60% lamp output, whereas the increase between 60% and 80% was considerably smaller. The smaller increase observed at higher illumination settings may reflect a nonlinear physiological response, but other factors, including plant development, canopy geometry, water status, or environmental conditions, may also have contributed. The observed differences demonstrate the potential of MiniBiosphere for future experiments designed to investigate plant responses to variable illumination under more extensively replicated conditions.

Conventional leaf level gas exchange instruments provide well established methods for quantifying photosynthesis and transpiration in defined leaf areas, but they also introduce methodological limitations. Measurements using clamp-on leaf chambers require manipulation of individual leaves and may alter their immediate environment through mechanical contact, localized shading, and changes in CO₂ concentration, illumination, temperature, humidity, or airflow. Localized shading can affect leaf gas exchange measurements through lateral CO₂ diffusion within the leaf, particularly in homobaric species (Pieruschka et al., 2006). Chamber gaskets and pressure differences can introduce additional measurement artifacts (Pons and Welschen, 2002; Jahnke and Pieruschka, 2006). Photosynthesis in a selected leaf region is also influenced by whole plant source–sink relationships, including the transport and utilization of assimilated carbon in other organs, and therefore local leaf measurements do not necessarily represent integrated whole plant gas exchange (Paul and Foyer, 2001; Kölling et al., 2015). Although modern leaf level instruments allow precise regulation of measurement conditions and can operate on attached leaves without removing them from the plant, these conditions may differ from the surrounding cultivation environment. In contrast, MiniBiosphere measures integrated chamber level CO₂ exchange while plants remain in their cultivation positions, preserving the existing canopy arrangement and illumination geometry without requiring individual leaf clamping. Nevertheless, this approach introduces its own uncertainties, including physical chamber leakage, changes in CO₂ concentration during sealed measurements, internal air mixing, substrate-associated CO₂ exchange, sensor performance, and projected leaf area estimation. The additional empty chamber characterization demonstrated concentration dependent background CO₂ loss, averaging 1.180 ppm min⁻¹ at 1700 ppm and 1.500 ppm min⁻¹ at 2000 ppm, providing an experimental basis for correcting one of these effects. Accordingly, the two approaches should be regarded as complementary: leaf-level instruments provide detailed measurements of selected leaf regions, whereas MiniBiosphere enables assessment of integrated plant–environment responses under the established cultivation arrangement.

One crucial aspect of the present system is the integration of imaging and environmental measurements into a common experimental framework. Daily image acquisition enables non-destructive monitoring of the projected leaf area while environmental conditions and CO₂ exchange are recorded simultaneously. Combining these datasets provides a foundation for future investigations into the complex relationships between morphology, environmental conditions, and carbon assimilation during plant growth.

Another important research capability is the possibility of relating plant physiological responses to the technical requirements of environmental treatments. In the present study, measurements of electrical power consumption and photon flux density at different lamp duties were combined with chamber level CO₂ exchange measurements from the lettuce validation experiment. This provides an initial quantitative comparison of plant responses with the electricity required to generate the corresponding illumination settings. The measurements also demonstrate that the relationship between lamp duty, actual photon output, and electrical power consumption is not strictly linear, emphasizing the importance of characterizing the real operating conditions rather than relying only on programmed settings or theoretical equipment specifications. The additional development of an empirical electrical power prediction model further extends this capability by allowing the energy requirements of different spectral illumination configurations to be estimated without measuring each combination individually. The blind validation demonstrated good agreement between predicted and measured electrical power consumption, with a mean absolute error of 1.53 W across ten previously unmeasured configurations. This provides an additional tool for planning experimental illumination treatments and comparing their expected electrical requirements before applying them to plants. In combination with chamber CO₂ exchange measurements and plant imaging, such predictions could support future investigations of biological responses in relation to the energy costs of specific experimental conditions. While the model provides useful estimates for experimental planning, direct measurements of the selected illumination settings remain preferable when accurate electrical power consumption is required for quantitative comparisons of plant responses and energy requirements. Although the present study does not establish the energetic efficiency of lettuce cultivation, it demonstrates a practical approach for future investigations of plant performance in relation to equipment energy requirements. Such comparisons could contribute to the development and evaluation of more energy efficient illumination strategies for CEA.

The primary objective of this paper is to introduce the foundational design blueprint of the MiniBiosphere and to demonstrate its baseline operational viability. The platform is intended to provide a link between fundamental plant research and CEA development, allowing hypotheses derived from molecular and physiological studies to be investigated under controlled cultivation conditions while also characterizing the technical requirements of the experimental treatments. Accordingly, a comprehensive characterization of the system’s high-resolution thermodynamic and optical performance, such as microclimatic spatial temperature gradients or physiological responses under rapid, fluctuating light regimes, is intentionally omitted from this study. Rather than presenting a fully optimized commercial product, this work establishes that the core hardware-software integration functions reliably on a conceptual level, providing a solid foundation upon which these advanced, fine-scale characterizations can be built.

Beyond its immediate laboratory applications, the MiniBiosphere architecture may support the development and evaluation of technologies intended for larger controlled environment agriculture systems. For example, laboratory experiments could be used to investigate illumination strategies, environmental control methods, or physiological monitoring approaches before their potential implementation in production facilities. The centralized server architecture also allows multiple MiniBiosphere instruments to operate within a common control and data-management environment, providing opportunities for comparative research across separate experimental units. Future developments include advanced gas analysis, internal air recirculation arrangements for CO₂ and humidity regulation without external air replacement, and adaptive environmental control strategies. In particular, model-based and AI-assisted approaches are currently being developed and tested to investigate the feasibility of adjusting environmental conditions in response to plant related measurements. Such work may eventually contribute to predictive control systems and physiological digital twin approaches for CEA, although their performance and applicability to commercial cultivation require separate validation.

Overall, the presented results demonstrate that the MiniBiosphere functions as an integrated experimental platform for controlled plant cultivation and physiological measurements. The combination of programmable illumination, environmental regulation, imaging, and gas-exchange measurements provides a robust basis for future studies investigating the intricate interactions between environmental conditions, energy use, and plant physiological responses.

## 8. Conclusions

This work presents MiniBiosphere, a modular laboratory-scale research platform developed to investigate interactions between plant physiology, controlled environmental conditions, and the technological systems used to establish those conditions. The platform integrates programmable multi-spectral lighting, environmental regulation, individual pot irrigations, automated plant imaging, chamber level CO₂ exchange measurements and centralized experimental control and data acquisition. In a first experiment with lettuce, it was shown that these subsystems can operate in a coordinated way and that changes in apparent chamber CO₂ uptake can be detected over a sequence of illumination settings. The measured CO₂ uptake changed in the expected direction following the changes in lamp duty, providing an initial demonstration of the platform’s capability to monitor plant responses under different illumination settings.

The main advantage of MiniBiosphere is the possibility to configure its experimental architecture which allows to combine different biological observations and measurements related to the equipment in a common research workflow. The modular hardware, alternative imaging configurations and centralized server infrastructure enable the expansion of experimental instrumentation and management of several MiniBiosphere units within one research facility. The experimentally validated electrical power prediction model further demonstrates how measured equipment characteristics can be used to estimate the technical requirements of illumination treatments that have not been individually characterized. Further developments planned include more detailed optical and gas analysis instrumentation, more extensive physiological studies and adaptive control strategies. Model-based and AI-assisted environmental control strategies are in development and testing, but remain to be validated and their contributions to resource-use efficiency remain open questions for further research.

## Acknowledgements

The design, construction and commissioning of the MiniBiosphere platform were supported by University of Turku research infrastructure funding (PI Prof. Emerita Eva-Mari Aro), the Business Finland “Learning-LED” project, and the Technology Industries of Finland Centennial Foundation’s Future Makers funding. Current research is supported by the Research Council of Finland (RCF) Nordic Food Profi8 project (grant no. 365293), and for Joshua Nabuti by the European Union’s Horizon Europe research and innovation programme under the Marie Skłodowska-Curie grant agreement No. 101125250 (UTU-GreDiT). We thank Dr. Mika Keränen for his key role in preparing the research infrastructure funding application and coordinating the technical design and procurement of the system. We also thank Antti Kontto for his technical assistance with sensors, actuators, and control hardware, and Jarkko Ruhanen for his active support in adapting equipment and software for scientific research applications.

## Notes

### Competing Interest Statement

The authors have declared no competing interest.

## REFERENCES

Benke, K., Tomkins, B., 2017. Future food-production systems: vertical farming and controlled-environment agriculture. Sustainability: Science, Practice and Policy 13(1), 13–26. 10.1080/15487733.2017.1394054

Cafuta, D., Dodig, I., Cesar, I., Kramberger, T., 2021. Developing a modern greenhouse scientific research facility—A case study. Sensors 21(8), 2575.10.3390/s21082575

Castelló Ferrer, E., Rye, J., Brander, G., Savas, T., Chambers, D., England, H., Harper, C., 2019. Personal Food Computer: A new device for controlled-environment agriculture. In: Arai, K., Bhatia, R., Kapoor, S. (Eds.), Proceedings of the Future Technologies Conference (FTC) 2018, Volume 2. Advances in Intelligent Systems and Computing, vol. 881. Springer, Cham, pp. 1077–1096. 10.1007/978-3-030-02683-7_79

Engler, N., Krarti, M., 2021. Review of energy efficiency in controlled environment agriculture. Renewable and Sustainable Energy Reviews 141, 110786. 10.1016/j.rser.2021.110786

Graamans, L., Baeza, E., van den Dobbelsteen, A., Tsafaras, I., Stanghellini, C., 2018. Plant factories versus greenhouses: Comparison of resource use efficiency. Agricultural Systems 160, 31–43. 10.1016/j.agsy.2017.11.003

Granier, C., Aguirrezabal, L., Chenu, K., Cookson, S.J., Dauzat, M., Hamard, P., Thioux, J.-J., Rolland, G., Bouchier-Combaud, S., Lebaudy, A., Muller, B., Simonneau, T., Tardieu, F., 2006. PHENOPSIS, an automated platform for reproducible phenotyping of plant responses to soil water deficit in Arabidopsis thaliana permitted the identification of an accession with low sensitivity to soil water deficit. New Phytologist 169(3), 623–635. 10.1111/j.1469-8137.2005.01609.x

Hemming, S., de Zwart, F., Elings, A., Petropoulou, A., Righini, I., 2020. Cherry tomato production in intelligent greenhouses—Sensors and AI for control of climate, irrigation, crop yield, and quality. Sensors 20(22), 6430. 10.3390/s20226430

Jahnke, S., Pieruschka, R., 2006. Air pressure in clamp-on leaf chambers: A neglected issue in gas exchange measurements. Journal of Experimental Botany 57(11), 2553–2561. 10.1093/jxb/erl003

Kaiser, E., Kusuma, P., Vialet-Chabrand, S., Folta, K., Liu, Y., Poorter, H., Woning, N., Shrestha, S., Ciarreta, A., van Brenk, J., Karpe, M., Ji, Y., David, S., Zepeda, C., Zhu, X.-G., Huntenburg, K., Verdonk, J.C., Woltering, E., Gauthier, P.P.G., Courbier, S., Taylor, G., Marcelis, L.F.M., 2024. Vertical farming goes dynamic: optimizing resource use efficiency, product quality, and energy costs. Frontiers in Science 2, 1411259. 10.3389/fsci.2024.1411259

Kölling, K., George, G.M., Künzli, R., Flütsch, P., Zeeman, S.C., 2015. A whole-plant chamber system for parallel gas exchange measurements of Arabidopsis and other herbaceous species. Plant Methods 11, 48. https://link.springer.com/article/10.1186/s13007-015-0089-z

Montoya, A.P., Obando, F.A., Osorio, J.A., Morales, J.G., Kacira, M., 2020. Design and implementation of a low-cost sensor network to monitor environmental and agronomic variables in a plant factory. Computers and Electronics in Agriculture 178, 105758. 10.1016/j.compag.2020.105758

Orsini, F., 2026. Efficiency and opportunities in vertical farming and greenhouse horticulture. npj Sustainable Agriculture 4, 85. 10.1038/s44264-026-00197-y

Paul, M.J., Foyer, C.H., 2001. Sink regulation of photosynthesis. Journal of Experimental Botany 52(360), 1383–1400. 10.1093/jexbot/52.360.1383

Pieruschka, R., Schurr, U., Jensen, M., Wolff, W.F., Jahnke, S., 2006. Lateral diffusion of CO₂ from shaded to illuminated leaf parts affects photosynthesis inside homobaric leaves. New Phytologist 169(4), 779–788. 10.1111/j.1469-8137.2005.01605.x

Pons, T.L., Welschen, R.A.M., 2002. Overestimation of respiration rates in commercially available clamp-on leaf chambers. Complications with measurement of net photosynthesis. Plant, Cell & Environment 25(10), 1367–1372. 10.1046/j.1365-3040.2002.00911.x

Rizzini, L., Favory, J.-J., Cloix, C., Faggionato, D., O’Hara, A., Kaiserli, E., Baumeister, R., Schäfer, E., Nagy, F., Jenkins, G.I., Ulm, R., 2011. Perception of UV-B by the Arabidopsis UVR8 protein. Science 332(6025), 103–106. 10.1126/science.1200660

Salvatori, N., Alberti, G., Muller, O., Rascher, U., Peressotti, A., 2021. A low-cost automated growth chamber system for continuous measurements of gas exchange at canopy scale in dynamic conditions. Plant Methods 17, 69. 10.1186/s13007-021-00772-z

Shamshiri, R.R., Kalantari, F., Ting, K.C., Thorp, K.R., Hameed, I.A., Weltzien, C., Ahmad, D., Shad, Z.M., 2018. Advances in greenhouse automation and controlled environment agriculture: A transition to plant factories and urban agriculture. International Journal of Agricultural and Biological Engineering 11(1), 1–22. 10.25165/j.ijabe.20181101.3210

Tisné, S., Serrand, Y., Bach, L., Gilbault, E., Ben Ameur, R., Balasse, H., Voisin, R., Bouchez, D., Durand-Tardif, M., Guerche, P., Chareyron, G., Da Rugna, J., Camilleri, C., Loudet, O., 2013. Phenoscope: an automated large-scale phenotyping platform offering high spatial homogeneity. The Plant Journal 74(3), 534–544. 10.1111/tpj.12131

Yan, Z., Wang, C., Li, Z., Li, X., Cheng, F., Lin, D., Yang, Y., 2023. Supplementary white, UV-A, and far-red radiation differentially regulates growth and nutritional qualities of greenhouse lettuce. Plants 12(18), 3234. 10.3390/plants12183234

Zhen, S., Bugbee, B., 2020. Far-red photons have equivalent efficiency to traditional photosynthetic photons: Implications for redefining photosynthetically active radiation. Plant, Cell & Environment 43(5), 1259–1272. 10.1111/pce.13730

