## Supplemental files for "MiniBiosphere: Design and Validation of Laboratory Scale Platform for Controlled Environment Plant Research"

### SUPPLEMENT MATERIAL

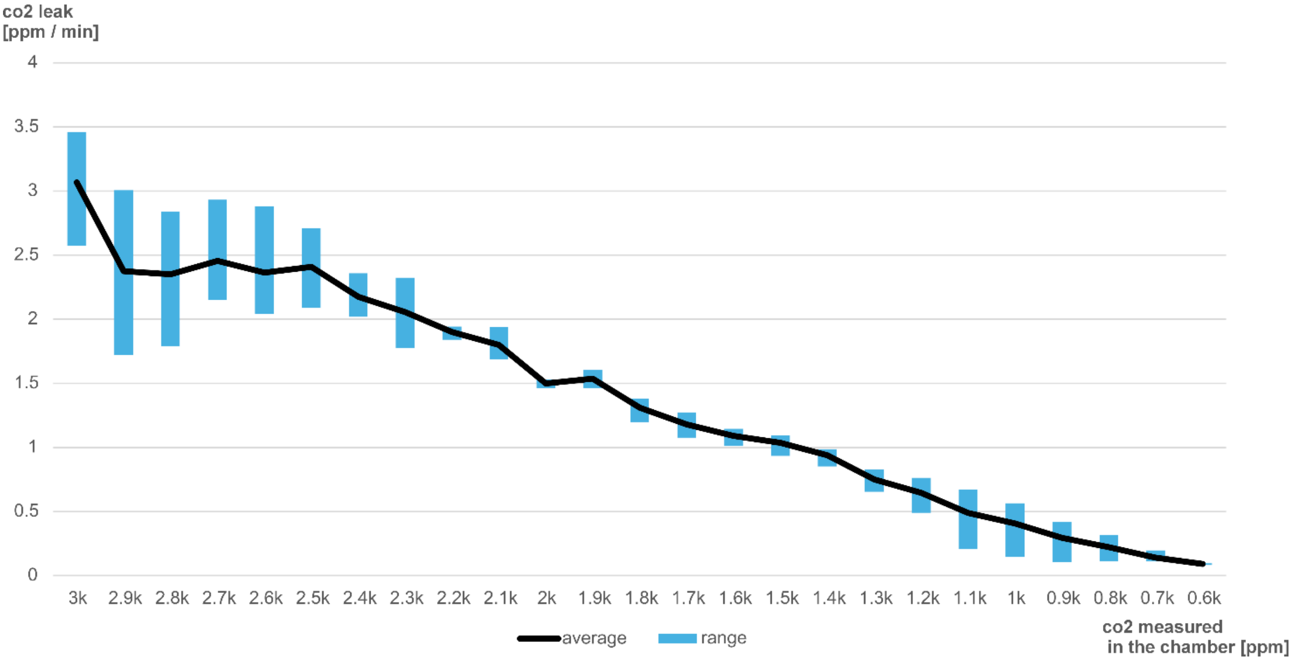


**Supplemental Figure S1.** Measured empty-chamber $CO_2$ leak. Leak was concentration dependent as the gradient between inside chamber pumped $CO_2$ and the outer environment influenced the speed of $CO_2$ removal.

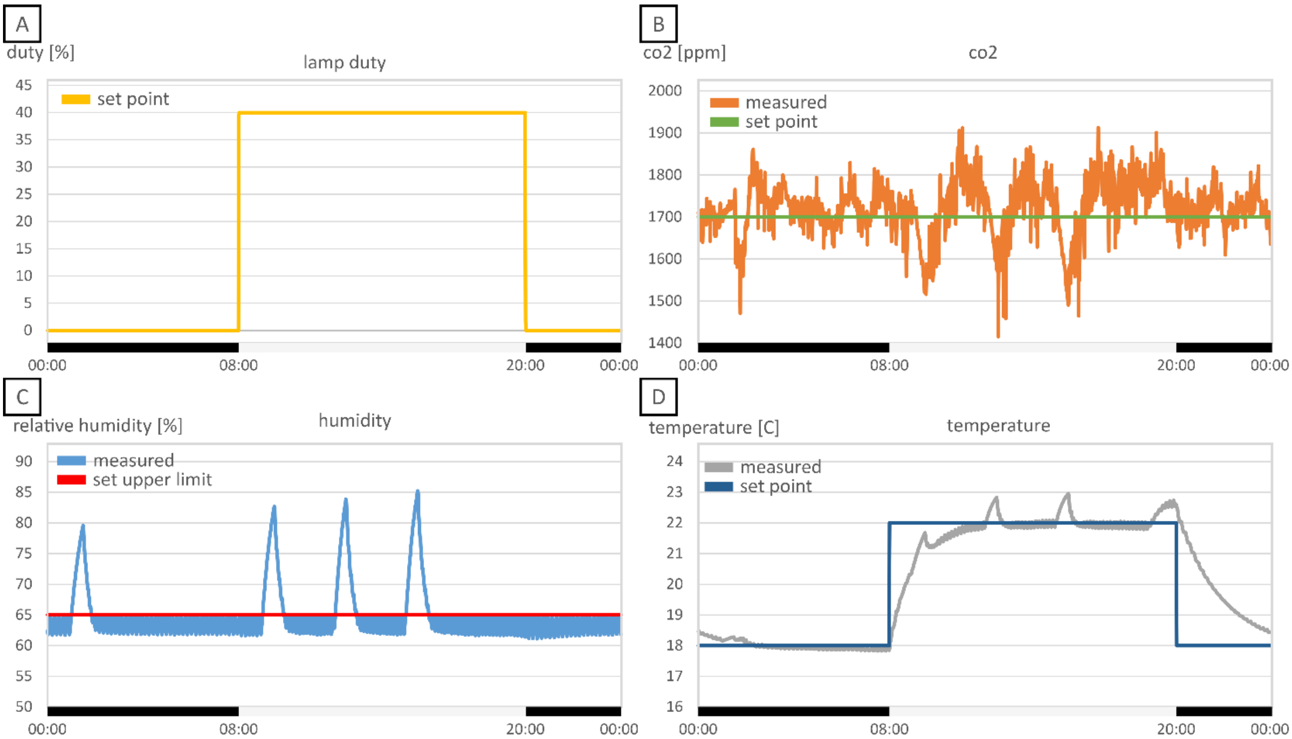


**Supplemental Figure S2.** Representative time series of illumination control and chamber environmental conditions during a selected 24-hour period of the MiniBiosphere lettuce validation experiment. (A) Programmed LED duty. (B) Measured chamber $CO_2$ concentration and nominal $CO_2$ control setpoint in the gas mixer. (C) Measured relative humidity and the programmed humidity control threshold set for maximum value while not measuring $CO_2$ assimilation periods. (D) Measured chamber temperature and the corresponding day/night temperature setpoints. Environmental measurements were averaged into minute intervals, and LED duty was calculated as the time-weighted average of recorded command states within each minute. The plots illustrate environmental control behavior during actual cultivation conditions, including transient deviations from the prescribed settings.

| Duty | Blue | Green | Red | Deep Red | Far Red | White |
| ---: | ---: | ---: | ---: | ---: | ---: | ---: |
| **10** | 7.79 | 3 | 10.15 | 12.41 | 1.03 | 7.63 |
| **20** | 17.08 | 6.06 | 22.28 | 27.21 | 2.23 | 16.79 |
| **30** | 26.01 | 7.62 | 34 | 41.55 | 3.39 | 25.7 |
| **40** | 34.66 | 11.94 | 45.21 | 55.59 | 4.54 | 34.26 |
| **50** | 44.41 | 15.25 | 57.82 | 71.06 | 5.77 | 43.54 |
| **60** | 57.45 | 19.17 | 73.84 | 90.18 | 7.19 | 55.43 |
| **70** | 74.68 | 23.79 | 94.6 | 114.06 | 8.84 | 70.44 |
| **80** | 94.76 | 28.83 | 118.66 | 141.22 | 10.6 | 87.72 |
| **90** | 114.1 | 33.71 | 142.16 | 167.62 | 12.32 | 104.52 |
| **100** | 138.23 | 38.84 | 170.48 | 199.17 | 14.24 | 125.08 |

**Supplemental Table S1.** Photon flux (umol $m^{-2}$ $s^{-1}$) measured at plant height under individual spectral LED channels at PWM duty cycles ranging from 10% to 100%. Measurements were performed using SpectraPen, with the growth platform plastic cover positioned above the sensor to reproduce the optical conditions experienced by plants during cultivation as close as possible.
